# PolyJuice: an Embodied AI Agent for Cellular Pharmacology with Minimal Laboratory Retrofitting

**DOI:** 10.64898/2026.12.17.775009

**Authors:** Zhe Liu, Chen Chen, Zhaohui Du, Xianhao Wang, Xiwen Cao, Jiaxuan Zhou, Qingwu Zeng, Minting Pan, Ting Xiao, Dongzhan Zhou, Zhe Wang, Qi Wang

## Abstract

Cellular pharmacology requires context-aware models for cell-specific drug-response prediction, cross-species transfer and compound screening. Yet computational predictions remain weakly connected to experimental feedback, while robotic experimentation often requires specialized infrastructure and substantial laboratory modification. Here we present PolyJuice, an embodied AI agent for cellular pharmacology. It predicts responses in unseen cell types and distinguishes drug effects across normal and diseased tissues and developmental stages. Protein sequence representations extend cross-species transfer beyond ortholog-based mapping, while a compact classifier enables high-throughput drug-cell screening across cancer cell lines. With minimal laboratory modification, it executes cellular workflows using the same equipment and consumables as human experimenters. In leukemia cell experiments, PolyJuice identified an unexpected increase in apparent cell viability following meropenem treatment and coordinated cell-free assays and fluorescence imaging to investigate this anomaly, revealing interference with the CCK-8 assay. By lowering infrastructure barriers, PolyJuice make integrated cellular pharmacology accessible to more laboratories and support a science-as-a-service model.

## Introduction

Cellular pharmacology seeks to understand how drugs alter cellular states and functions, and why the same compound can elicit different responses across cell types and biological contexts[1]. Such differences arise from the molecular characteristics of individual cells and their surrounding environments, shaping drug efficacy, toxicity and therapeutic selectivity[2, 3]. Understanding these context-dependent effects is essential for evaluating drug responses, identifying promising therapeutic candidates and translating findings across biological systems[4]. Advances in single-cell and multi-omics technologies[5] have made it increasingly possible to characterize cellular heterogeneity and investigate drug effects at higher resolution[6]. However, the diversity of cellular states and the complexity of their responses continue to pose substantial challenges for systematic pharmacological investigation[7, 8].

Artificial intelligence (AI) offers new opportunities to address these challenges[9]. Recent single-cell perturbation models, including scGen[10], CPA[11], chemCPA[12] and CRISP[13], have demonstrated the potential to predict drug-induced transcriptional changes and characterize cellular responses from high-dimensional molecular profiles. These advances provide a foundation for cell-resolved drug-response modelling and computational prioritization of candidate compounds[14]. Nevertheless, the broader needs of cellular pharmacology extend beyond predicting transcriptional responses in individual cell types. Understanding how drug effects vary across molecular contexts[15], transferring response knowledge between species[16], interpreting the biological programs underlying predicted responses and screening large collections of compounds remain distinct and often disconnected tasks. Moreover, predictions in previously unobserved cellular backgrounds remain challenging[17], particularly when molecular context and perturbation data are incomplete. An integrated computational framework that connects these complementary capabilities and supports downstream experimental investigation is therefore needed.

Computational predictions, however, remain hypotheses until they are tested experimentally. Changes in gene expression do not necessarily translate into corresponding changes in cell viability, proliferation or other functional phenotypes[18]. Drug compounds may also interfere with the assays used to measure these effects, creating discrepancies between experimental readouts and underlying biological responses[19]. Wet-lab validation is therefore indispensable, both for assessing predicted drug effects and for identifying unexpected observations that require further investigation[20]. More importantly, experimental results should inform subsequent analyses and validation procedures, allowing computational hypotheses to be examined and refined through successive rounds of experimentation[21, 22].

Yet most cell-based experiments still rely on human researchers to prepare samples, handle liquids, operate instruments and interpret experimental readouts[23]. These procedures require considerable time and specialized expertise, limiting the throughput and scalability of pharmacological studies[24]. Robotic liquid handling and automated laboratory systems have improved the efficiency of selected experimental operations[25, 26]. However, many existing solutions depend on dedicated workstations, specialized instrumentation or predefined workflows that require substantial adaptation of laboratory environments[27]. This creates a barrier to their adoption in conventional biological laboratories, where instruments, consumables and experimental procedures are already organized around human researchers[28]. In addition, robotic execution and computational analysis are often implemented as separate components, making it difficult to connect drug-response prediction, experimental execution and result-guided follow-up within a unified workflow.

Here we present PolyJuice, an integrated workflow for cellular pharmacology that connects multi-omics drug-response modelling with experimental investigation in conventional laboratory environments. Through natural-language requests, PolyJuice-agent coordinates complementary computational models to predict drug-induced transcriptional responses, investigate context-dependent drug effects, transfer response knowledge across species and prioritize candidate compounds for screening. These capabilities enable the analysis of drug responses across unseen cell types, tissues and developmental stages, and reveal biologically relevant transcriptional programs associated with apoptosis, hormone signalling and inflammatory regulation. PolyJuice further extends computational predictions to large-scale drug-cell screening across cancer cell lines. When physical validation is required, its embodied component translates selected tasks into executable robotic procedures and monitors their execution through visual feedback. The complete additional hardware setup costs less than US$4,500, while using conventional laboratory equipment and consumables with minimal modification to existing facilities. In leukemia cell experiments, PolyJuice-Agent coordinated robotic assays and identified an unexpected increase in CCK-8 signals following meropenem exposure. Subsequent cell-free controls and fluorescence imaging revealed interference with the assay readout without widespread cell death. By integrating computational pharmacology with experimentally guided investigation in existing laboratory environments, PolyJuice offers a practical route towards more accessible cellular pharmacology and a science-as-a-service model.

## Results

### PolyJuice organizes cellular modelling and embodied experimentation into an intent-driven workflow

Cellular pharmacology involves more than predicting how a drug alters gene expression. A research question may require comparing responses across cellular contexts, interpreting the underlying biological programmes, transferring predictions across species or prioritizing compounds for further investigation. We developed PolyJuice to organize these complementary capabilities within a unified research workflow. Researchers interact with PolyJuice through PolyJuice-Agent, a natural-language interface that translates research requests into computational and experimental tasks and invokes the corresponding models and services (Fig. 1a and Supplementary Fig. 1). This allows different stages of pharmacological investigation to be initiated from a common research intent.

**Figure 1.**
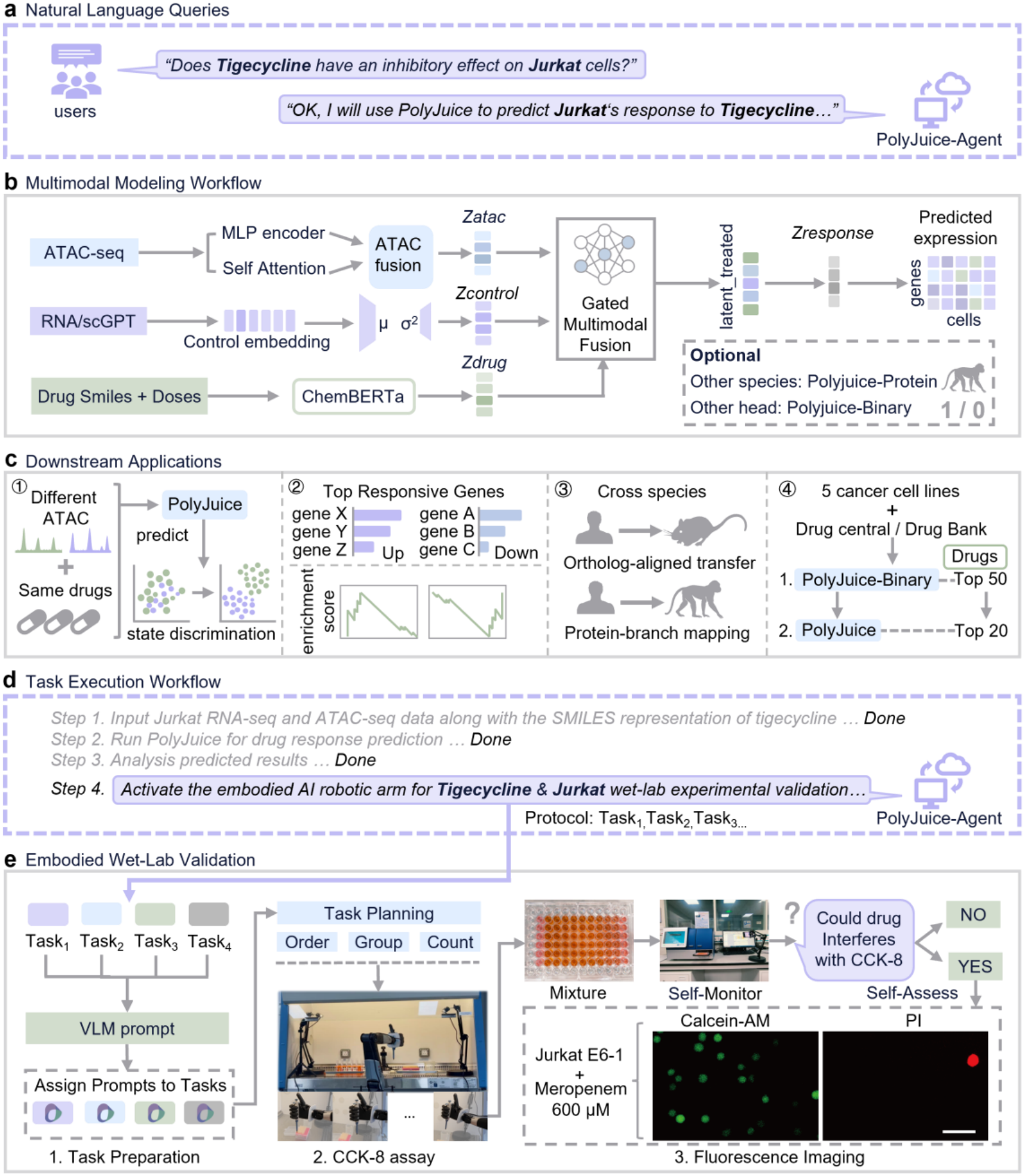
Overview of Polyjuice and its workflow. **(a)** Natural language queries for drug response prediction in PolyJuice-Agent, using tigecycline and Jurkat cells as an example. **(b)** PolyJuice has three main inputs. Single-cell ATAC-seq and control-state RNA expression are used to represent the cellular background, while drug SMILES and optional doses provide chemical information. They are integrated through a gated multimodal fusion module to predict drug-perturbed gene expression. Alternative configurations support protein-assisted cross-species mapping and binary Drug-cell prediction. **(c)** Downstream applications: ①PolyJuice enables comparative predictions under identical drug treatment conditions across distinct ATAC-seq backgrounds, ②Ranking drug-responsive genes and performing functional enrichment analysis within the Drug-cell treatment space to investigate the biological effects of drug treatment. ③Two cross-species transfer strategies: an ortholog-based gene-space approach for transferring and aligning perturbation response knowledge, and a protein-assisted mapping approach that aligns gene expression representations without requiring direct ortholog mapping. ⑤Large-scale two-stage screening to identify compounds with predicted responses across five cancer cell lines. **(d)** Task execution workflow in PolyJuice-Agent, integrating data input, drug response prediction and result analysis, followed by activation of an embodied AI robotic arm for cell-based experimental validation. **(e)** Embodied cell-based validation of PolyJuice predictions. Schematic of the automated experimental validation workflow. To validate PolyJuice-predicted drug responses, the robotic arm executes a series of predefined experimental protocols to perform CCK-8 assays, while PolyJuice-Agent monitors the microplate reader results. If the CCK-8 assay indicates a potential drug-induced cellular response, a subsequent fluorescence assay is performed to independently validate the response and assess potential interference with the CCK-8 assay system.

At its computational core, PolyJuice predicts drug-induced transcriptional responses by integrating the initial molecular state of a cell with drug-related information (Fig. 1b). Control-state RNA profiles characterize the baseline transcriptional state, while chromatin accessibility provides complementary information about the regulatory context. Together with drug structure and dosage information, these features are integrated through a gated fusion module to predict post-treatment gene expression.

The predicted expression profiles support four complementary applications (Fig. 1c). First, by applying the same drug perturbation to different chromatin backgrounds, PolyJuice enables comparative investigation of drug responses across tissues, disease states and developmental stages. This provides a means to examine how cellular context shapes the effects of a given compound. Second, predicted expression changes can be ranked by their magnitude and direction, followed by functional enrichment analysis to connect responsive genes with biological pathways and generate hypotheses about drug-associated processes. Third, PolyJuice supports cross-species response transfer through two complementary mapping strategies. Ortholog-based mapping establishes explicit gene-level correspondence between species, enabling direct alignment of expression profiles when reliable one-to-one orthologs are available. For cases where direct ortholog alignment is insufficient or less suitable, PolyJuice-Protein uses protein sequence representations and an adapter to map species-specific expression information into the shared model space. These strategies provide alternative routes for transferring cellular response representations across species. Finally, to support large-scale screening, we constructed a cell-context-resolved, multispecies binary drug-cell dataset and developed PolyJuice-Binary for predicting drug-cell response associations. By incorporating cell-specific molecular backgrounds, this complementary model enables rapid prioritization without requiring full transcriptional response reconstruction. It can therefore serve as an initial screening stage, with PolyJuice subsequently providing more detailed molecular characterization of prioritized candidates.

Importantly, embodied experimentation is an optional extension of the computational workflow, allowing PolyJuice to support standalone in silico investigations or proceed to physical validation when required (Fig. 1d). Once experimental validation is requested, PolyJuice-Agent translates the selected task into a sequence of robotic operations. A robotic arm manipulates conventional pipettes and laboratory consumables to perform cell-based assays, including liquid aspiration, transfer, dispensing and tip disposal (Fig. 1e). The execution is guided by observations of the physical environment rather than relying solely on an uninterrupted sequence of predefined actions. Camera observations are interpreted by a vision-language model (VLM), which assesses whether the preconditions for an operation are satisfied and verifies its completion and identifies potential risks. These assessments guide task initiation, transitions between operations and termination when anomalies are detected.

Beyond monitoring physical operations, PolyJuice-Agent also evaluates experimental outcomes. Following CCK-8 assays, it retrieves microplate-reader measurements through a visual interface, identifies unexpected signals and determines whether additional fluorescence-based validation is warranted. The workflow therefore establishes two connected feedback processes: visual observations guide robotic actions according to the observed experimental state, while experimental readouts inform subsequent validation. Embodiment in PolyJuice thus extends beyond robotic manipulation to the integration of environmental perception, physical execution and experiment-guided decision-making.

### PolyJuice predicts transcriptional drug responses in unseen cell types

Predicting drug responses in cell types absent from model training provides a stringent test of whether a model captures transferable perturbation patterns rather than cell-specific associations. We evaluated this capability using the NeurIPS single-cell drug perturbation benchmark, following three predefined data splits in which different cell types were held out for testing (Fig. 2a and Supplementary Table 1). Visualization of control cells from the training set showed that the basal cellular state representations learned by PolyJuice preserved the coarse-grained structure of major cell populations across all three data splits (Supplementary Fig. 2). Compared with CRISP[13], CellOT[16], scGen[10], Biolord[29], chemCPA[12] and CPA[11], PolyJuice achieved performance comparable to CRISP and substantially outperformed the other methods across the evaluated splits, as measured by expression reconstruction (R²) and the Pearson correlation of predicted versus observed expression changes relative to control (PrΔ) among the top 50 differentially expressed genes (Fig. 2b and Supplementary Table 2). These results indicate that PolyJuice can recover drug-induced transcriptional responses beyond the cell types represented during training.

**Figure 2.**
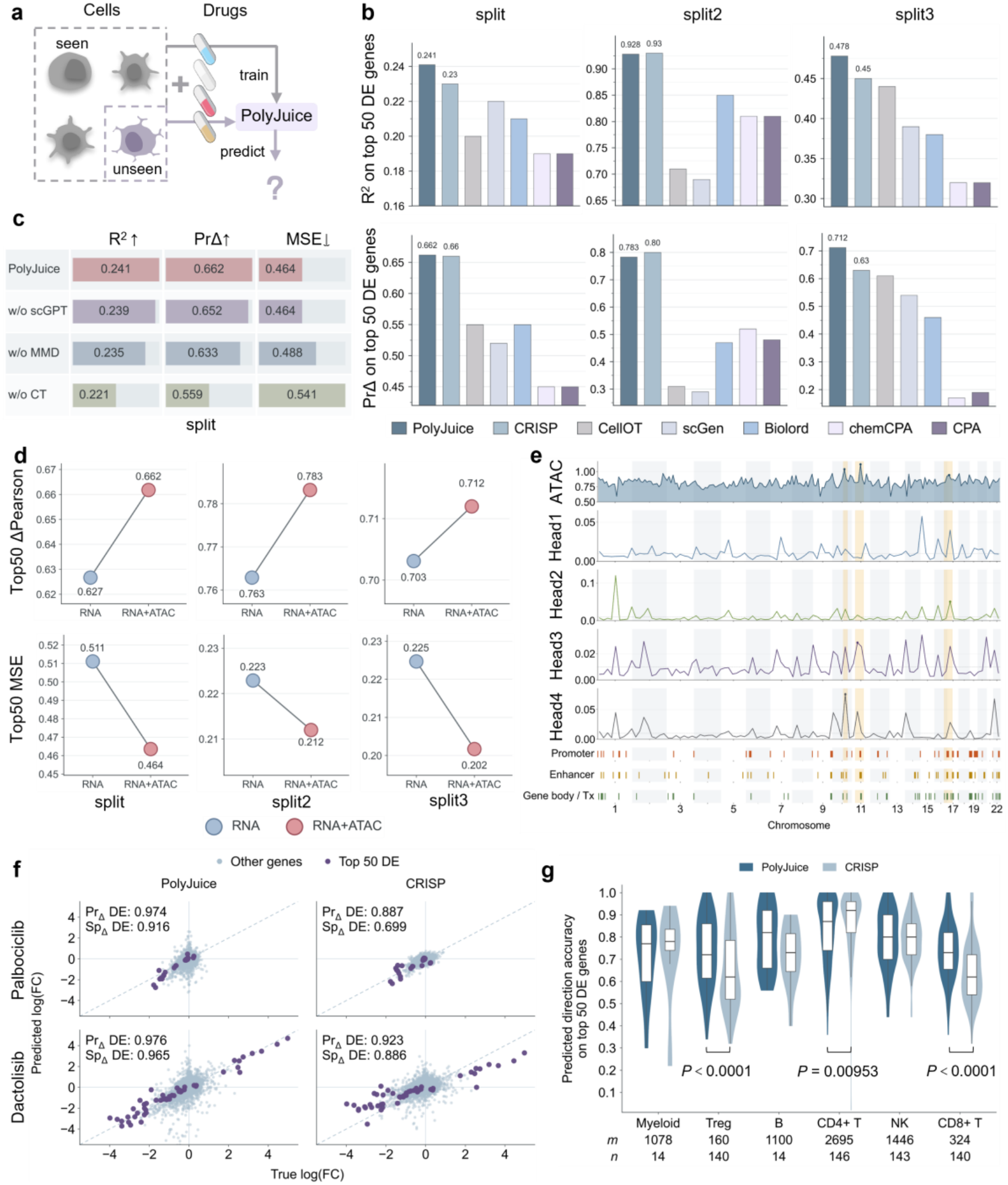
Evaluation of Polyjuice for drug-response prediction in unseen cell types. **(a)** A schematic illustration of unseen cell-type prediction, with selected cell types held out from model training. **(b)** Comparison with CRISP, CellOT, scGen, Biolord, chemCPA and CPA across three NeurIPS dataset splits, using R² and PrΔ on the top 50 DE genes. **(c)** Ablations on one NeurIPS dataset split (split) without scGPT input, maximum mean discrepancy (MMD) or cell-type auxiliary supervision (CT). **(d)** Comparison of RNA-only and RNA+ATAC inputs across three NeurIPS dataset splits to assess the contribution of ATAC chromatin context. **(e)** B cell ATAC-seq signals, four attention-head profiles, and promoter, enhancer and transcribed-region annotations across the 22 autosomes. **(f)** Observed versus predicted expression changes in ood B cells for palbociclib and dactolisib. Points represent genes, highlighted points denote the top 50 DE genes. Pearson and Spearman correlations are reported for these genes. **(g)** Direction accuracy across six ood cell types for top 50 DE genes, m denotes the number of control cells within each cell type, and n denotes the number of cell type-drug combinations.

We next examined which components contributed to this generalization. Replacing scGPT-derived cell embeddings with control-state RNA profiles resulted in only a modest performance decline, indicating that the model can retain substantial predictive capacity using directly observed cellular expression profiles. By contrast, removing cell-type-specific auxiliary supervision caused the largest deterioration, reducing PrΔ by approximately 16%, while the maximum mean discrepancy (MMD) constraint provided additional gains (Fig. 2c and Supplementary Table 3.).

We further investigated whether chromatin accessibility contributes information beyond baseline transcriptional profiles. Incorporating ATAC-seq improved prediction across all three data splits, increasing PrΔ by 1.3-5.6% and reducing mean squared error by 4.9-10.2% compared with RNA-only modelling (Fig. 2d and Supplementary Table 3.). This improvement suggests that chromatin accessibility provides complementary information about cellular regulatory states that is not fully captured by baseline RNA expression. In B cells, the four ATAC attention heads showed genomic distributions, with high-weight regions corresponding to accessible chromatin and promoter, enhancer and transcribed-region annotations (Fig. 2e). These patterns suggest that the model learns nonuniform chromatin representations that may help contextualize drug-induced transcriptional changes.

We then examined whether this predictive capability extended to individual gene responses under pharmacologically distinct perturbations. In B cells, PolyJuice predicted the transcriptional responses to palbociclib, a CDK4/6 inhibitor[30], and dactolisib, a dual PI3K-mTOR inhibitor[31], with both drugs showing stronger agreement with observed expression changes than CRISP (Fig. 2f). For the top 50 differentially expressed genes, Pearson correlations reached 0.974 and 0.976, respectively, compared with 0.887 and 0.923 for CRISP. Spearman correlations also improved for both treatments, indicating better agreement in the relative ordering of gene responses.

Finally, we assessed response-direction prediction across six held-out cell types (Fig. 2g). PolyJuice achieved directional accuracies of 73.4% in regulatory T cells and 73.6% in CD8⁺ T cells, exceeding CRISP by 8.1 and 9.2 percentage points, respectively (both Holm-adjusted P < 0.0001). A smaller improvement was also observed in B cells, whereas performance in CD4⁺ T cells was slightly lower than that of CRISP. This variation highlights that the contribution of molecular context is cell-type dependent. These results indicate that PolyJuice can transfer gene-level response directionality to unseen cellular backgrounds, with prediction performance shaped by the molecular and regulatory context of each cell type.

### Chromatin-informed modelling captures context-dependent drug responses across tissues and developmental stages

Drug responses are shaped by the biological state of the cells in which they occur. The same compound may engage different transcriptional programmes in malignant and non-malignant tissues, and its effects may change as tissues develop. Understanding these differences is important for assessing tissue selectivity, anticipating effects on healthy tissues and identifying age-associated response patterns. Because chromatin accessibility reflects the regulatory landscape within which transcriptional responses unfold, we investigated whether PolyJuice could use this information to characterize drug responses across distinct tissue and developmental contexts.

We first examined disease-associated differences using ATAC-seq profiles from normal lung tissue and lung adenocarcinoma (LUAD), while keeping the control-state RNA input fixed. Four lung cancer-related drugs were applied to both chromatin backgrounds to predict their corresponding transcriptional responses (Fig. 3a). The predicted profiles following cisplatin and erlotinib treatment showed distinct distributions between normal lung and LUAD in UMAP space (Fig. 3b). This separation was observed across all four compounds, with ARI values ranging from 0.62 to 0.77 and cisplatin showing the greatest separation (ARI = 0.773; Fig. 3c and Supplementary Table 4). These results suggest that differences in chromatin context can give rise to distinct predicted transcriptional responses under the same drug treatment. Such comparisons could help identify compounds with potentially divergent effects in malignant and normal tissues, providing a basis for investigating tumour-associated responses and prioritizing candidates for further assessment of tissue selectivity.

**Figure 3.**
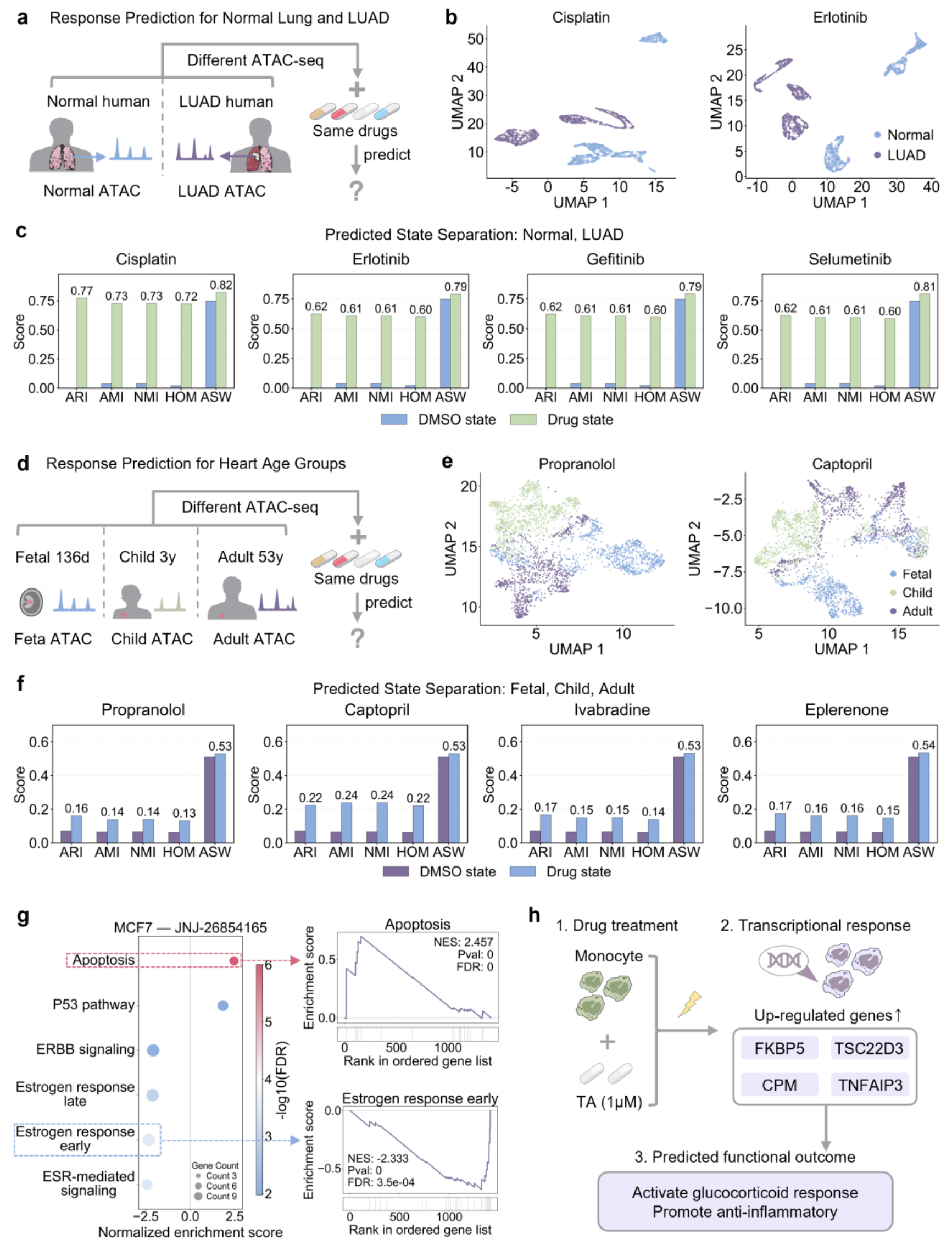
Predictions under different ATAC conditions and functional enrichment analysis of drug responses. **(a)** A schematic illustration of the same four drug response perturbations applied to ATAC-seq profiles and their corresponding gene expression derived from two distinct tissues: normal lung and lung adenocarcinoma (LUAD). **(b)** UMAP visualization of predicted gene expression in normal lung and LUAD following perturbation with Cisplatin or Erlotinib. **(c)** Separation of predicted DMSO and drug-treated states for four compounds in normal lung and LUAD, assessed using the adjusted Rand index (ARI), adjusted mutual information (AMI), normalized mutual information (NMI), homogeneity (HOM), and rescaled average silhouette width (ASW). **(d)** A schematic illustration of the same four drug response perturbations applied to ATAC-seq profiles and their corresponding gene expression derived from three distinct age groups: fetal (136 days), child (3 years), and adult (53 years). **(e)** UMAP visualization of predicted gene expression in three age groups following perturbation with Captopril or Propranolol. **(f)** Separation of predicted DMSO and drug-treated states for four compounds across three age groups. **(g)** Visualization of gene-set enrichment analysis of predicted responses to JNJ-26854165 in MCF7 cells. Six representative genes were selected to illustrate the main biological findings, with 11 additional genes shown in Supplementary Fig. 3. Circle position indicates the normalized enrichment score, and colour intensity represents statistical significance. GSEA was performed between 256 predicted perturbed profiles and 256 control profiles using the signal-to-noise statistic and 1,000 phenotype-based permutations, with significance assessed using FDR q-values. **(h)** A schematic illustration of monocyte response interpretation for triamcinolone acetonide (TA), PolyJuice predicts TA-associated upregulation of FKBP5, TSC22D3, TNFAIP3 and CPM in the monocyte background. These predicted transcriptional changes are linked to inferred glucocorticoid-responsive and anti-inflammatory programs.

We next explored whether this context dependence extended across developmental stages. Using left ventricular ATAC-seq profiles from a fetus (136 days), a child (3 years) and an adult (53 years), we predicted responses to four cardiovascular drugs (Fig. 3d). Captopril and propranolol showed age-associated differences in their predicted expression distributions, although considerable overlap remained between groups (Fig. 3e). All four compounds exhibited higher ARI values than DMSO, with captopril showing the greatest separation (ARI = 0.223; Fig. 3f and Supplementary Table 5). These patterns suggest that developmental changes in chromatin context are accompanied by differences in predicted drug responses. This provides a potential computational approach for exploring age-associated pharmacological effects and identifying developmental contexts that warrant further investigation.

To examine the biological programmes underlying these predicted responses, we performed gene set enrichment analysis (GSEA) for JNJ-26854165 (serdemetan) in MCF7 breast cancer cells (Fig. 3g and Supplementary Fig. 3). Apoptosis-related genes showed significant positive enrichment (NES = 2.457), accompanied by a positive trend in the p53 pathway. In contrast, early estrogen response genes were negatively enriched (NES = −2.333, FDR = 3.5 × 10⁻⁴), together with late estrogen response and ERBB signalling. These opposing patterns point to coordinated changes in cell-death and hormone-associated transcriptional programmes, consistent with reported interactions between estrogen receptor signalling and p53-dependent apoptosis in breast cancer[32, 33]. We further examined triamcinolone acetonide (TA) responses in monocytes, where PolyJuice predicted increased expression of FKBP5, TSC22D3, TNFAIP3 and CPM (Fig. 3h and Supplementary Fig. 4). These genes are associated with glucocorticoid signalling and inflammatory regulation, and their induction is consistent with previously reported transcriptional responses to TA in primary human monocytes[34, 35]. Together, these examples illustrate how PolyJuice can connect predicted drug-induced expression changes with biologically relevant pathways and genes, providing a basis for generating and prioritizing hypotheses about drug-associated cellular processes.

### PolyJuice enables cross-species drug-response transfer beyond ortholog-based mapping

Transferring pharmacological knowledge across species is important for connecting cellular studies with preclinical models and human disease. However, species differences in gene repertoires and cellular regulation, together with the scarcity of matched perturbation data, make cross-species drug response prediction challenging. We therefore developed two complementary strategies to extend PolyJuice across species, using conserved gene correspondences where available and protein-derived representations to establish an alternative route for cross-species mapping.

We first evaluated ortholog-based transfer from human to mouse using Müller glial cells[36]. Mouse RNA profiles were mapped to the human model gene space through one-to-one orthologous genes, while mouse ATAC-seq profiles provided the target-species chromatin context (Fig. 4a). Without mouse perturbation data for adaptation, the model achieved a Top50 PrΔ of 0.268, indicating limited transfer of the human-trained drug response patterns. Incorporating a small proportion of mouse drug perturbation data progressively improved prediction on held-out drugs, increasing Top50 PrΔ to 0.350, 0.429 and 0.556 with 5%, 10% and 20% adaptation, respectively (Fig. 4b and Supplementary Table 6). At 20% adaptation, the mean squared error (MSE) decreased to 1.563. Notably, the model without ATAC-seq reached a Top50 PrΔ of only 0.316 and an MSE of 4.443 under the same adaptation setting. These results highlight the contribution of target-species chromatin information to cross-species transfer, particularly when only a limited amount of perturbation data is available for model adaptation.

**Figure 4.**
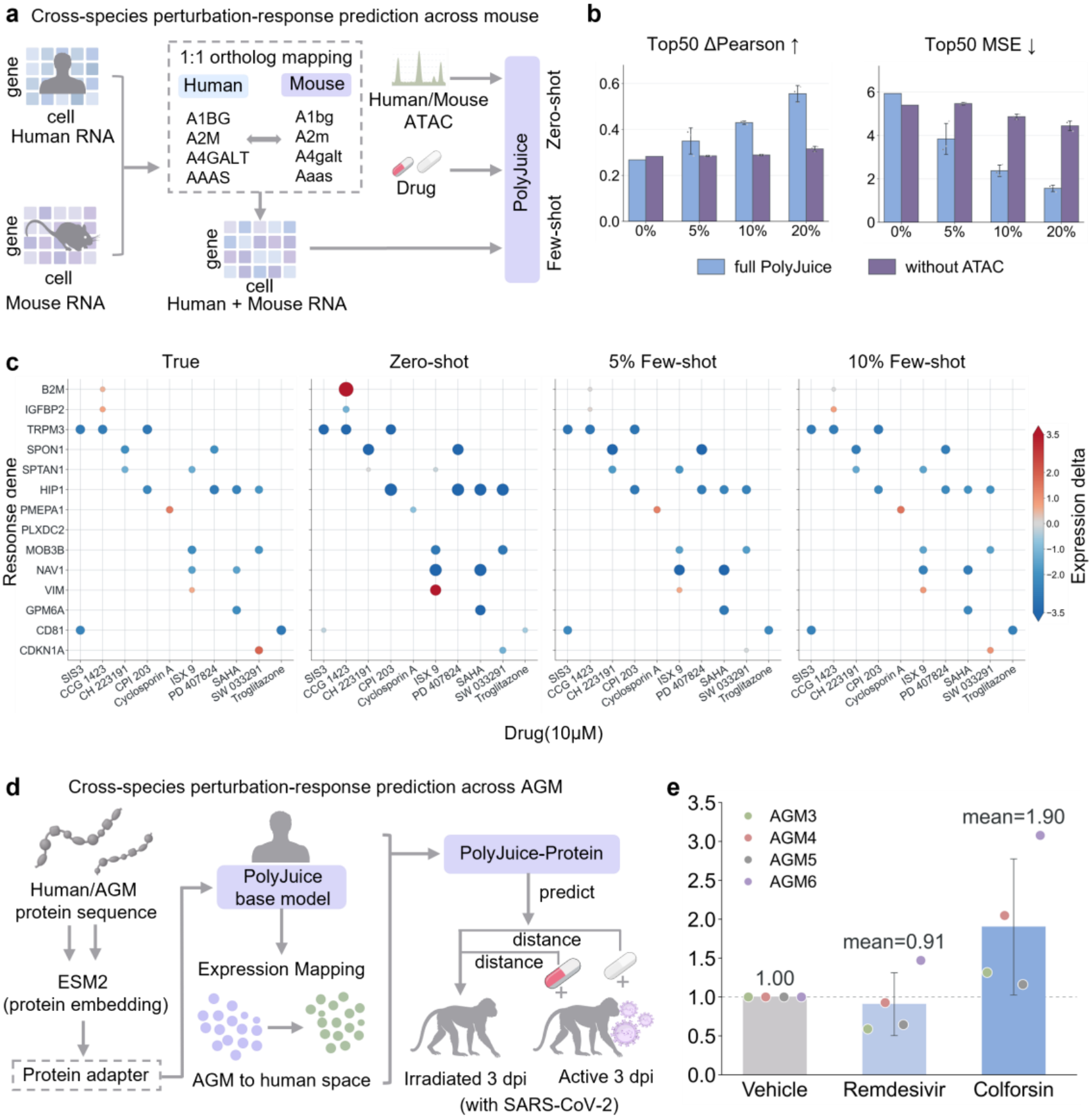
Cross-species transfer through ortholog alignment and protein branch expression mapping. **(a)** A schematic illustration of human-to-mouse cross species transfer design. One-to-one ortholog mapping aligns mouse RNA to the human model gene space for zero-shot prediction and few-shot adaptation in mouse Müller glia. **(b)** Comparison of Top 50 DE PrΔ and MSE between full PolyJuice and the model without the ATAC branch with three seeds (0, 1 and 2), on mouse Müller glia data under zero-shot and 5%, 10% and 20% few-shot adaptation settings. **(c)** Selected observed and predicted gene-drug responses at 10 μM, comparing zero-shot, 5% and 10% few-shot adaptation. Colour represents signed expression change and dot size its absolute magnitude. **(d)** A schematic illustration of human-to-African green monkey (AGM) with SARS-CoV-2 cross species mapping design. Protein-assisted map to AGM cells using ESM2-derived protein embeddings and a human-trained adapter connected to the Polyjuice base model. Predicted myeloid-cell expression states following virtual perturbation with Remdesivir or Colforsin in four monkeys sampled 3 days after inoculation with active SARS-CoV-2 (Active 3 dpi). Predictions are assessed for their proximity to the untreated myeloid reference state sampled 3 days after inoculation with inactivated SARS-CoV-2 (Irradiated 3 dpi). **(e)** Expression predicted by PolyJuice-Protein for myeloid cells from four monkeys under the two drug-perturbation conditions. The y axis shows the distance to this reference in the predicted expression-signature space, normalized to the corresponding vehicle value, which is set to 1. Lower normalized distances indicate that the predicted drug-perturbed expression state is closer to the control reference state. Colours identify the four monkeys.

At the gene level, adaptation also improved the agreement between predicted and observed expression changes for representative gene-drug pairs at 10 μM, including both response direction and magnitude (Fig. 4c). This indicates that cross-species transfer extends to individual transcriptional responses, providing a means to prioritize candidate drug-gene interactions for subsequent investigation in the target species.

To extend cross-species transfer beyond explicit gene-level correspondence, we developed PolyJuice-Protein, which establishes an alternative mapping through protein sequence representations. Unlike ortholog-based mapping, this strategy does not require predefined one-to-one ortholog assignments between species. Instead, frozen ESM2 embeddings derived from species-specific protein sequences are combined with a human-trained adapter to map gene expression profiles into the shared cellular latent space of PolyJuice (Fig. 4d). This provides a sequence-based route for cross-species alignment, allowing the framework to accommodate species-specific gene representations without relying on direct ortholog matching.

We applied this approach to myeloid cells from four SARS-CoV-2-infected African green monkeys sampled three days after live-virus inoculation[37]. Cells collected at the corresponding time point following inactivated-virus inoculation served as the reference state. We then performed virtual perturbations with remdesivir and colforsin to examine their predicted effects on the infected myeloid-cell transcriptional state (Fig. 4e and Supplementary Table 7). Relative to the untreated state, which was normalized to a distance of 1 from the reference, Colforsin increased the mean distance to 1.90, with all four animals showing a shift away from the reference state. Remdesivir, in contrast, reduced the mean distance to 0.91, bringing the predicted expression state closer to the reference. This pattern is consistent with previous studies reporting reduced respiratory viral burden following remdesivir treatment in SARS-CoV-2-infected non-human primates[38]. The result illustrates how protein sequence-based mapping can extend drug-response modelling to non-human primate infection contexts and support the exploration of candidate interventions through predicted changes in host immune-cell states.

### A two-stage modelling strategy enables large-scale drug-cell screening across cancer cell lines

Large-scale pharmacological screening requires evaluating drug responses across diverse cellular backgrounds, often involving thousands of potential rug-cell combinations. Reconstructing transcriptional responses for every combination can be computationally demanding and requires matched baseline expression profiles. We therefore developed PolyJuice-Binary, a compact classification model that directly predicts binary drug-cell response associations from drug structures and chromatin accessibility profiles (Fig. 5a). We chose ATAC-seq to represent cellular context because its accessible regions are anchored to genomic coordinates, providing a basis for relating regulatory landscapes across species through DNA sequence alignment. This genome-based representation offers a route to cross-species transfer that extends beyond gene-expression matching, while its compact model architecture allows rapid evaluation of large numbers of rug-cell pairs.

**Figure 5.**
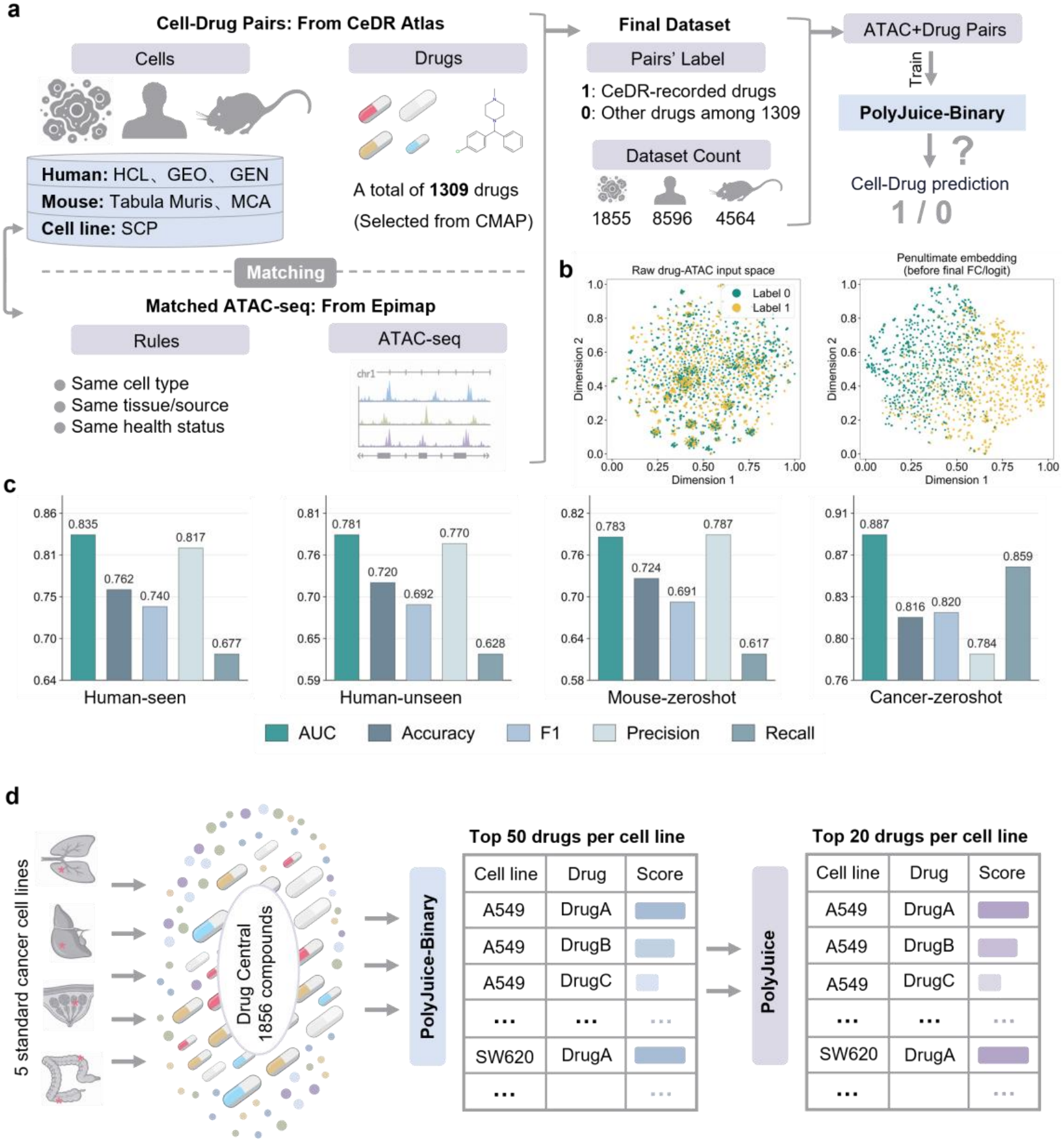
Binary drug-cell prediction and cancer drug screening. **(a)** A schematic illustration of dataset construction and training for the PolyJuice-Binary classification model. Construction of CeDR-derived drug-cell labels and matching of ATAC-seq by cell type, tissue or source, and health status. Positive labels denote drug-cell associations recorded in CeDR, negative labels are assigned to pairs involving other drugs from the library of 1,309 candidates from CMAP. The final dataset comprises 1,855 cancer cell line records, 8,596 human records and 4,564 mouse records. PolyJuice-Binary uses ATAC-drug pairs for model training and prediction. **(b)** t-SNE visualizations of concatenated drug-ATAC inputs and the classifier’s penultimate representation for 5,302 training pairs, coloured by label. **(c)** Polyjuice-Binary performance on the internal human seen set, unseen human cell types, mouse cells and human cancer cell lines. **(d)** Two-stage screening of 1,856 Drug Central structures across five cancer cell lines: A549, HCT116, SW620, MDA-MB-231 and MHCC97H. Polyjuice-Binary first selects 50 candidates per cell line according to predicted response and cross-background stability. SciPlex3-trained Polyjuice model then ranks predicted transcriptional perturbations, yielding 20 candidates per cell line and model dose.

To train the classifier, we constructed a multispecies dataset by integrating drug-cell associations from the CeDR Atlas[39] with reference ATAC-seq profiles from EpiMap[40], matched according to cell type, tissue origin and health status. The resulting dataset comprised 15,015 drug-cell records, including 8,596 from human cells, 4,564 from mouse cells and 1,855 from cancer cell lines (Supplementary Table 8-12). The learned intermediate representations showed clearer separation between positive and negative labels than the original drug-ATAC inputs (Fig. 5b).

We next evaluated whether these learned associations could generalize across cellular backgrounds. Four of the 18 human cell types were held out during training, while the remaining cell types were used for model development and internal evaluation. PolyJuice-Binary achieved an AUC of 0.835 and an accuracy of 0.762 on the internal human test set. Its AUC reached 0.781 on unseen human cell types, 0.783 on mouse cells and 0.887 on external cancer cell lines (Fig. 5c and Supplementary Table 13). These results demonstrate that drug-cell associations learned from reference chromatin contexts can be transferred across different cellular backgrounds and species, supporting the use of PolyJuice-Binary as a first-stage classifier for broader drug screening.

We then combined PolyJuice-Binary with the full PolyJuice model to establish a two-stage screening strategy. We selected FDA-approved drugs with valid SMILES representations from 4,099 structural records in DrugCentral[41]. Following structure standardization and deduplication, we screened the resulting 1,856 drugs across five cancer cell lines: A549, HCT116, SW620, MDA-MB-231 and MHCC97H (Fig. 5d). In the first stage, PolyJuice-Binary directly classified drug-cell combinations and prioritized the top 50 candidates for each cell line. In the second stage, the full PolyJuice model incorporated control-state RNA profiles to predict the transcriptional responses of these candidates. Compounds were subsequently ranked according to the magnitude of predicted expression changes, consistency across cellular backgrounds and their initial classification scores. Across four modelled doses, 20 candidates were retained for each cell line, yielding 400 prioritized drug-cell-dose combinations. This strategy connects rapid categorical screening with detailed molecular characterization, allowing large candidate libraries to be narrowed down before computational resources are devoted to reconstructing their transcriptional effects.

Several highly ranked compounds had independent evidence supporting their potential relevance to cancer biology (Supplementary Fig. 5). Albendazole, originally developed for parasitic infections, repeatedly appeared among the prioritized candidates for A549, SW620, MDA-MB-231 and MHCC97H cells. Previous studies have reported its inhibitory effects on colorectal cancer cell proliferation and its involvement in RNF20-associated tumour regulation[42]. Metformin, an antidiabetic drug, was also prioritized across A549, MDA-MB-231 and MHCC97H cells, consistent with recent evidence linking its effects in breast cancer to PRMT6-mediated histone regulation[43].

Since the training labels of PolyJuice-Binary indicate association or non-association, we introduced CCLE/DepMap[44] and PRISM[45] data for transfer learning to better align the model with empirical cytotoxicity tasks, to externally evaluated drug sensitivity in cancer cell lines. Using a data processing workflow similar to that used for DrugCentral, we obtained 2,354 drugs from DrugBank[46] and applied the screening strategy for subsequent prediction. Digoxin ranked among the top 10 candidates for MDA-MB-231 cells, while teniposide was prioritized across four cancer cell lines. Both compounds have previously been investigated for their effects on tumour-associated cellular processes[47, 48]. These examples illustrate how direct drug-cell classification, followed by transcriptomic characterization, can help identify compounds with potential applications beyond their original therapeutic indications and support cell-context-dependent drug repurposing studies.

### A retrofit-light embodied workflow executes and visually monitors cellular experiments in conventional laboratories

Biological laboratories are largely designed around human experimenters, with instruments, consumables and workflows adapted to manual operation. Bringing robotic automation into these environments often requires specialized equipment or substantial modification to existing laboratory infrastructure. We designed the embodied component of PolyJuice to operate within this existing environment, allowing a robotic arm equipped with a dexterous hand to manipulate conventional pipettes and laboratory consumables (Fig. 6). This compact configuration provides a low-cost route to robotic experimentation while preserving existing laboratory equipment and operating procedures.

**Figure 6.**
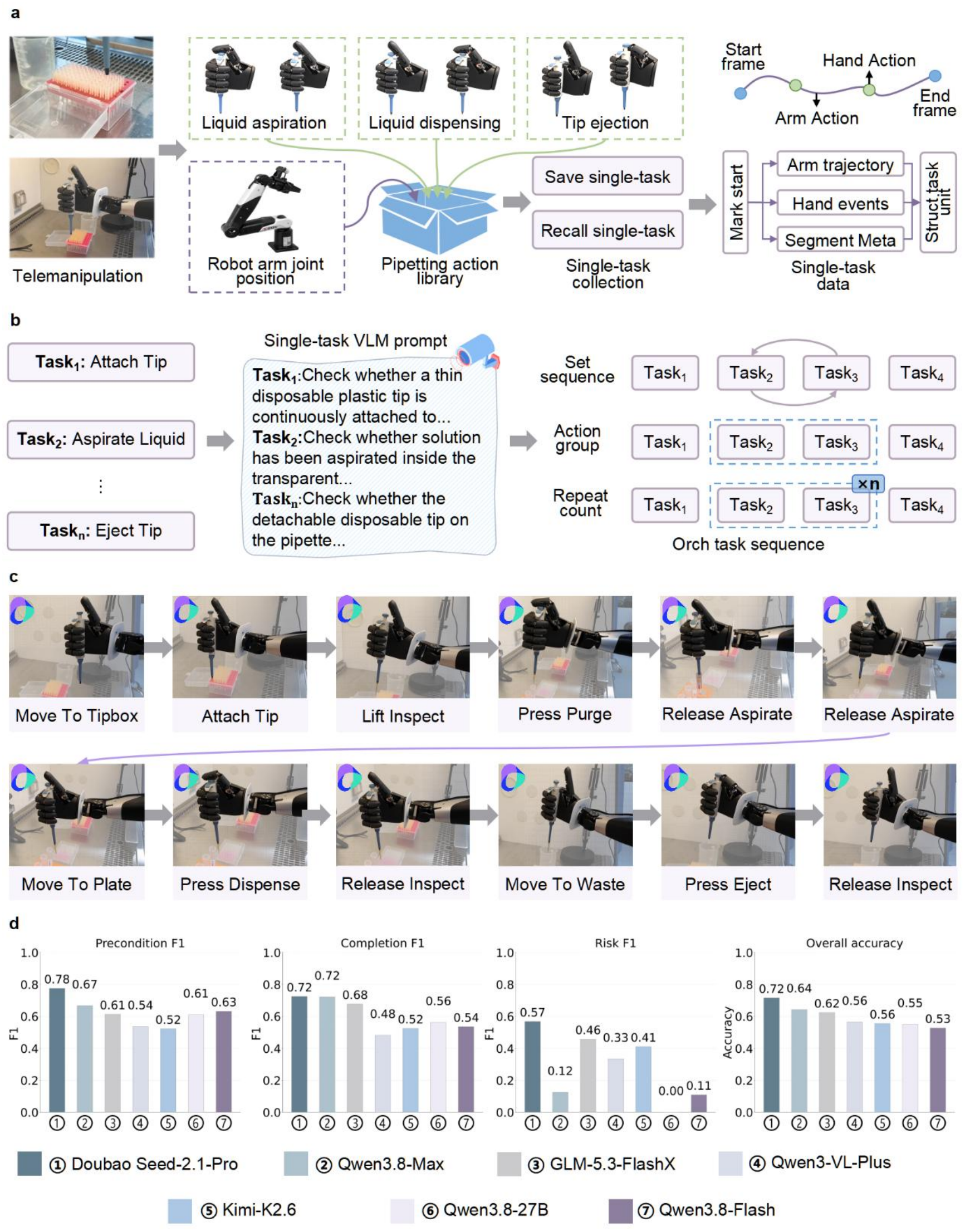
Reusable robotic pipetting tasks and vision-based assessment of execution states. **(a)** Collection of reusable pipetting actions through telemanipulation. Arm-joint trajectories, hand events and segment metadata are organized into task units for aspiration, dispensing and tip ejection. **(b)** Task planning combines execution order, action groups and repetition counts with task-specific vision-language model (VLM) prompts. **(c)** Representative execution frames show movement to the tip box, tip attachment and inspection, aspiration, transfer to the plate, dispensing, and tip disposal. **(d)** Comparison of seven VLMs in assessing action completion at each task step, using precondition F1, completion F1, risk F1 and overall accuracy.

A central aspect of this design is the separation of action acquisition from experimental procedure construction. We first collected a small library of basic pipetting operations through teleoperation, including liquid aspiration, dispensing and pipette tip ejection (Fig. 6a). The recorded arm trajectories and hand events were segmented into reusable, executable action units. Building on this library, PolyJuice-Agent adopts a coding-agent paradigm to translate experimental instructions into executable robotic procedures. It assembles the required action units by specifying their execution order, grouping and repetition count, allowing different experimental workflows to be constructed from the same set of basic operations (Fig. 6b). In this design, teleoperation provides the robot with a reusable vocabulary of physical actions, while the agent determines how these actions are organized for a given experiment. This programmatic composition of actions enables new experimental procedures to be configured without collecting large-scale motion trajectories to train a separate model for each protocol.

We demonstrated this approach through continuous pipetting operations using conventional laboratory consumables (Fig. 6c). The robotic arm moves to the tip box, attaches and inspects the pipette tip, aspirates liquid, transfers it to the target plate, dispenses the liquid and disposes of the used tip. Importantly, execution is guided by visual observations of the physical environment. A vision–language model (VLM) combines camera observations with task-specific prompts to assess whether the preconditions for each operation are satisfied, verify task completion and identify potential risks. An operation is initiated only when its preconditions are met. Following execution, successful completion triggers the next operation, whereas an incomplete action can be retried within a predefined limit and detected risks terminate the workflow. This feedback-driven organization allows the robotic procedure to progress according to the observed execution state, connecting task-level planning with physical interaction.

To evaluate the visual monitoring capability, we constructed a test set comprising 336 images (Supplementary Fig. 6), and compared seven VLMs across three dimensions: precondition assessment, completion verification and risk detection (Fig. 6d and Supplementary Table 14). Doubao Seed-2.1-Pro achieved the highest overall accuracy of 0.72, with F1 scores of 0.78, 0.72 and 0.57 across the three tasks, respectively. Qwen3.8-Max achieved a comparable completion F1 of 0.72, but its risk detection F1 was only 0.12. GLM-5.3-FlashX showed a more balanced performance, with corresponding F1 scores of 0.61, 0.68 and 0.46. These differences reveal that recognizing successful task execution and identifying potential risks involve distinct visual assessment capabilities. Both capabilities are needed for perception-guided experimentation, making task-specific visual assessment an important component of embodied laboratory workflows.

By combining low-cost hardware, agent-based procedure construction and perception-guided execution, PolyJuice brings programmable robotic experimentation into conventional laboratory environments. This provides an accessible foundation for connecting computational pharmacology with physical experiments and subsequent result-guided investigation.

### Embodied experiments characterize antibiotic responses in leukemia cell lines

To evaluate the applicability of PolyJuice to drug-cell combinations with limited experimental reference data, we investigated the responses of two human leukemia cell lines, Jurkat E6-1 and OCI-AML-2, to four clinically used antibiotics: tigecycline, meropenem, linezolid and vancomycin. Patients with leukemia are particularly susceptible to infections and frequently require antimicrobial treatment during the course of their disease. As certain antibiotics can exert pharmacological effects on mammalian cells beyond their antimicrobial activity, understanding their effects on leukemia cells may provide complementary information relevant to antibiotic evaluation in this patient population. PolyJuice-Binary first evaluated the eight antibiotic–cell combinations to identify potential cellular responses. Both cell lines were predicted to be sensitive to tigecycline, meropenem and linezolid, but non-sensitive to vancomycin.

Guided by PolyJuice-Binary predictions, PolyJuice-Agent coordinated robotic task execution and experimental data acquisition using conventional laboratory equipment and consumables. This established a sequential screening and validation workflow, in which computational predictions were used to prioritize drug-cell combinations for subsequent experimental characterization. The embodied system performed two independent rounds of CCK-8 assays for all four antibiotics in both cell lines. Preliminary observations showed changes in CCK-8 signals under tigecycline and meropenem treatment, whereas little change was observed under vancomycin and linezolid treatment (Fig. 7a and Supplementary Fig. 7). The predicted sensitivity classifications were largely consistent with the observed assay responses, with linezolid representing the only false-positive prediction. Further analysis revealed that linezolid was unseen during PolyJuice-Binary training, and its structurally similar neighbours contributed to a bias towards the sensitive class in the ChemBERTa embedding space (Supplementary Table 15). Such false positives are an acceptable trade-off in an initial screening stage, where retaining additional candidates for experimental validation is preferable to prematurely excluding potentially responsive compounds.

**Figure 7.**
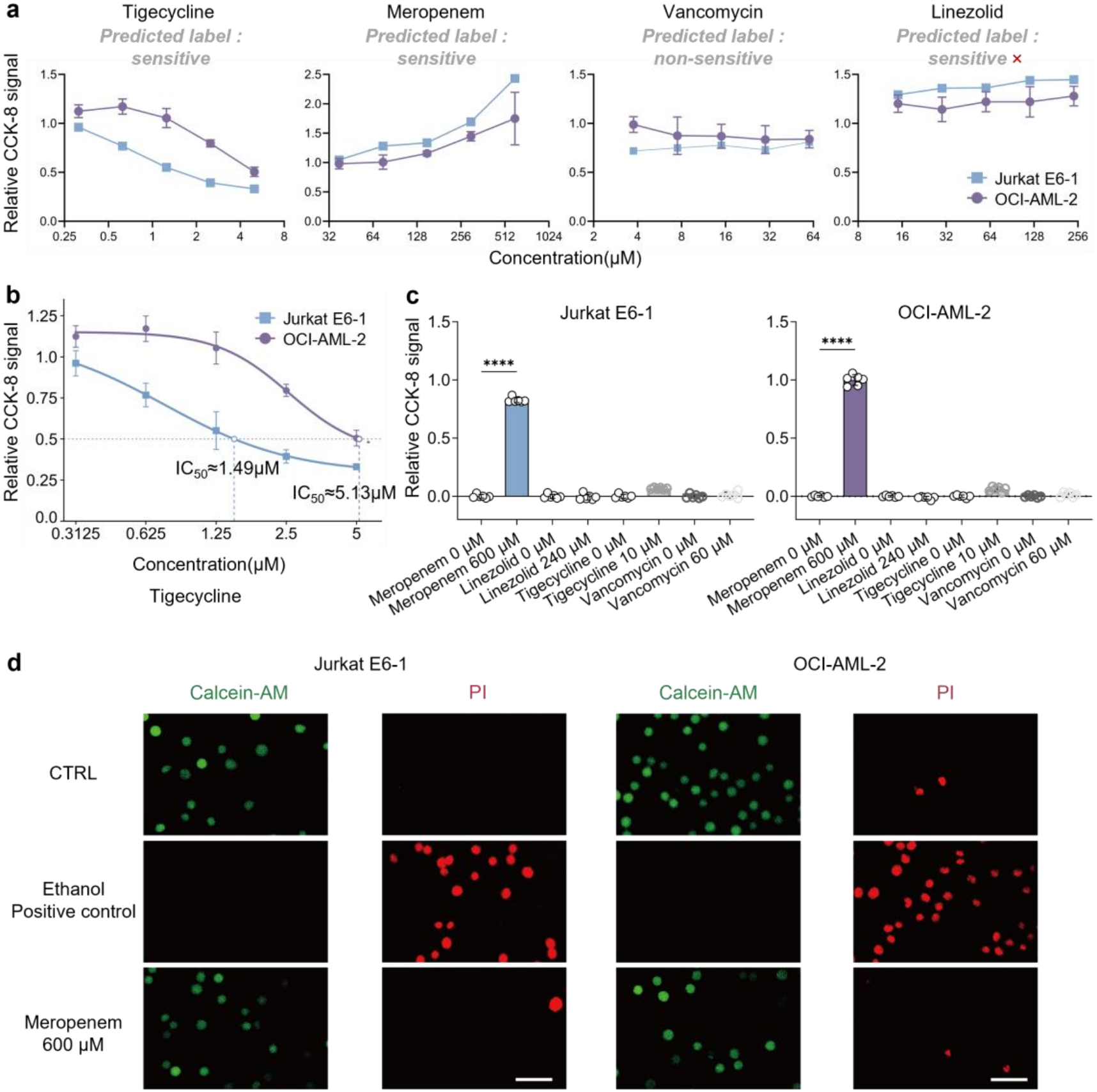
Effects of antibiotics on leukemia cells assessed by CCK-8 assays and fluorescence imaging. **(a)** PolyJuice-mediated CCK-8 assessment of responses to four antibiotics in Jurkat E6-1 and OCI-AML-2 cells, and the corresponding labels predicted by PolyJuice-Binary. Concentration-response curves for all four antibiotics are shown from the first of two independent experimental rounds. Complete results from the second validation round are provided in Supplementary Fig. 7. **(b)** Dose–response curve of Jurkat E6-1 and OCI-AML-2 cells treated with tigecycline, showing a concentration-dependent reduction in CCK-8 signals. The curve was fitted using a four-parameter logistic model. Data are mean ± s.d. (n = 6). **(c)** Cell-free CCK-8 assays performed to investigate anomalous signals identified during PolyJuice-mediated analysis. Meropenem (600 μM), linezolid (240 μM), tigecycline (10 μM) and vancomycin (60 μM) were compared with their respective drug-free controls under conditions corresponding to the two leukemia cell lines. Statistical significance is indicated as ****P < 0.0001. **(d)** Representative Calcein-AM/propidium iodide (PI) fluorescence images of Jurkat E6-1 and OCI-AML-2 cells following PolyJuice-coordinated validation. Images show untreated controls (CTRL), ethanol-treated positive controls and meropenem-treated cells (600 μM). Calcein-AM (green) indicates viable cells, whereas PI (red) indicates cells with compromised membrane integrity. Scale bars, 100 μm.

Tigecycline produced reproducible, concentration-dependent reductions in CCK-8 signals in both leukemia cell lines (Fig. 7a and Supplementary Fig. 7). In the first experimental round, a four-parameter logistic fit yielded an estimated IC_50_ of 1.49 μM for tigecycline in Jurkat E6-1 cells, in OCI-AML-2 cells, the mean CCK-8 signal at the highest tested concentration of 5 μM was 50.55% of the untreated control, not yet reaching 50% inhibition. Extrapolation of the fitted curve yielded an estimated IC₅₀ of approximately 5.13 μM (Fig. 7b). The response was observed in both T-lineage Jurkat E6-1 and myeloid OCI-AML-2 cells, indicating sensitivity across two distinct leukemia backgrounds, consistent with PolyJuice-Binary predictions. Previous studies have shown that tigecycline inhibits mitochondrial protein translation in acute myeloid leukemia cells and interacts with mitochondrial ribosomes in Jurkat cells[49, 50]. The inhibitory responses observed in both leukemia cell lines are consistent with these previously reported pharmacological effects, further supporting the biological relevance of the PolyJuice-Binary predictions. These findings illustrate the utility of integrating computational drug–cell prioritization with embodied experimental validation to investigate pharmacological responses across diverse cellular contexts.

### Agent-guided experimental validation distinguishes meropenem-associated assay interference from cellular responses

In contrast to the inhibitory response observed with tigecycline, meropenem treatment produced an unexpected, concentration-dependent increase in CCK-8 signals in both leukemia cell lines, suggesting an apparent increase in cell viability. This pattern was reproduced across two independent experimental rounds (Fig. 7a and Supplementary Fig.7). PolyJuice-Agent identified this anomalous pattern during result analysis and directed the embodied system to investigate whether the elevated signal reflected a genuine cellular response or assay interference. Under agent guidance, the robotic system performed cell-free CCK-8 measurements under conditions corresponding to the original cell-based experiments. Meropenem (600 μM) significantly increased the CCK-8 signal even in the absence of cells (Fig. 7c), demonstrating that meropenem can interfere with the CCK-8 assay independently of cellular activity.

To further assess the cellular effects of meropenem, PolyJuice-Agent coordinated Calcein-AM/propidium iodide (PI) fluorescence imaging of Jurkat E6-1 and OCI-AML-2 cells following meropenem exposure, together with untreated and ethanol-treated controls (Fig. 7d). These measurements provided complementary information on cell viability and membrane integrity. In comparison, meropenem-treated cells retained Calcein-AM-positive signals with limited PI staining, without an appreciable increase in cell abundance relative to untreated controls. These fluorescence observations further supported the interpretation that the elevated CCK-8 signal was associated with assay interference rather than substantial cell proliferation. Integrating the fluorescence observations with the cell-free controls indicated that the elevated CCK-8 signal could not be reliably interpreted as increased cellular viability.

This finding highlights a broader challenge in cellular pharmacology: changes in metabolic assay readouts do not necessarily reflect corresponding changes in cellular activity. Previous studies have demonstrated that chemical interference can affect WST-8-based measurements[51]. The meropenem experiments provide a direct example of this limitation under the present screening conditions. By linking anomalous result identification with targeted experimental controls and complementary cellular measurements, PolyJuice enabled the assessment of assay reliability before assigning biological significance to the observed response. Importantly, the follow-up experiments were initiated through agent-guided analysis of the preceding experimental results, illustrating how embodied execution and computational reasoning can work together to investigate unexpected observations.

## Discussion

Cellular pharmacology is shaped by interactions between compounds and the biological contexts in which they act. Understanding these interactions requires models that can move across cellular states, tissues and species, while connecting predicted responses to experimental evidence. PolyJuice addresses this challenge by bringing molecular modelling, drug screening and embodied experimentation into a unified research workflow. An important aspect of this design is the ability to accommodate different levels of pharmacological investigation. Detailed transcriptional modelling supports the characterization of drug-associated molecular changes, whereas compact classification enables broader drug–cell prioritization. Cross-species mapping further extends these capabilities to biological systems with limited perturbation data. By coordinating these complementary approaches through a common agent interface, PolyJuice provides a framework in which computational methods can be selected and combined according to the scientific question being investigated.

The ability to represent cellular context has broader implications for how drug responses are studied. A compound’s effects may differ between malignant and non-malignant tissues, change across developmental stages or vary between species. These differences are important for understanding tissue selectivity, evaluating preclinical models and identifying biological contexts in which a drug may have previously unrecognized effects. Chromatin-informed modelling provides an opportunity to examine such differences using the regulatory landscape of individual cellular backgrounds. At the same time, protein sequence-derived representations offer an alternative route for cross-species transfer when explicit one-to-one ortholog correspondence is unavailable. This is particularly relevant when extending human-derived pharmacological knowledge to species with different gene repertoires. Combined with functional interpretation of predicted expression changes, these capabilities could help researchers formulate hypotheses about drug-associated cellular programmes and prioritize them for further investigation.

An equally important challenge is making experimental capabilities accessible beyond highly specialized automation facilities. Most biological laboratories have already established instruments, consumables and operating procedures around human experimenters. PolyJuice adopts a retrofit-light approach that allows robotic operations to make use of these existing resources, with an additional hardware investment of less than US$4,500 in our implementation. This provides a practical alternative to constructing dedicated automated workstations and may broaden the range of laboratories able to introduce robotic experimentation.

The underlying organization of robotic tasks also offers an opportunity to rethink how experimental automation is developed. PolyJuice separates the acquisition of basic physical actions from the construction of experimental procedures. Once established as reusable operations, these actions can be assembled by a coding agent into executable workflows according to the requested experiment. This programmatic organization reduces the need to develop and train a separate motion policy for every new protocol, while allowing experimental procedures to evolve through the addition and recombination of existing capabilities. Visual perception further connects these programs to the physical environment, providing information about whether an operation can proceed, has been completed or requires intervention. Such a combination of reusable actions, programmatic task construction and environmental feedback could support a more flexible form of laboratory automation, particularly in settings where experimental procedures vary but the underlying physical operations are shared. The significance of embodiment, however, extends beyond the execution of experimental procedures. Scientific measurements require interpretation, and unexpected observations often determine what should be investigated next. The meropenem-associated CCK-8 interference in this study provides an example. An anomalous signal prompted additional controls and an independent fluorescence assessment, which helped distinguish assay interference from widespread cellular damage. This case illustrates how an agent can connect experimental observations with subsequent experimental decisions, supporting the evaluation of evidence as an integral part of the research workflow. Such capabilities may be particularly valuable in cellular pharmacology, where metabolic measurements, cell viability and drug-associated molecular responses can reflect different aspects of cellular behaviour. The ability to recognize discrepancies between measurements and initiate appropriate follow-up experiments could help improve the reliability of computationally guided investigations.

Several challenges remain. The predictive performance of PolyJuice depends on the coverage and quality of available perturbation and reference multi-omics datasets. Database-derived binary associations also reflect existing annotation coverage and require further prospective validation against experimentally measured responses. Although protein sequence-based mapping removes the requirement for explicit one-to-one ortholog assignments, its generalizability across more distantly related species remains to be established. Experimental demonstrations in this study were focused on selected leukemia cell lines, antibiotics and liquid-handling procedures. Broader evaluations across cell types, compound classes and experimental modalities will be important for assessing the applicability of the framework. Improving visual assessment, execution reliability and the diversity of reusable robotic operations will further expand its capabilities.

Ultimately, PolyJuice points towards a more accessible way of conducting cellular pharmacology, in which computational modelling, experimental execution and result-guided investigation can be accessed through a connected service. By lowering both the infrastructure and operational barriers to these capabilities, this approach may help distribute advanced experimental resources across a wider scientific community and contribute to the development of science as a service.

## Methods

### Datasets and preprocessing

#### NeurIPS dataset

We used the NeurIPS single-cell perturbation dataset and the SciPlex3 single-cell perturbation dataset for training and evaluating PolyJuice. Both datasets were obtained from the CRISP, preserving the expression matrices, gene order, cell annotations, drug SMILES, dose values, control labels, and data split assignments. The NeurIPS dataset contains 240,059 cells and 18,211 genes across six peripheral blood immune cell populations: B cells, myeloid cells, natural killer cells, CD4+T cells, CD8+T cells, and regulatory T cells. It includes 144 chemical conditions represented by SMILES, with DMSO as the negative control.

#### SciPlex3 dataset

The SciPlex3 dataset contains 581,777 cells from three cell lines: A549, K562, and MCF7, covering 187 treatment compounds and solvent controls. We used the 5,000 highly variable genes retained in the SciPlex3 preprocessing output. No additional library-size normalization or log transformation was applied to either expression matrix.

#### Dose

Dose values were taken directly from the preprocessed dose_val field. NeurIPS included values of approximately 0.007092, 0.070922, and 1.0, SciPlex3 included 0, 0.001, 0.01, 0.1, and 1.0. The correspondence between these values and the original experimental concentrations was maintained separately.

#### RNA Control-state

Control-state inputs were constructed using the computational matching strategy adopted by CRISP. Untreated cells with matched biological backgrounds were used to define the baseline state for each treated cell. In NeurIPS, controls were matched by the type_donor field, which combines cell type and donor identity. In SciPlex3, controls were matched by cell line. Matching was performed separately within each data split. For groups containing matched controls, the baseline input for each treated cell was calculated as the mean representation of untreated cells in the same group, whereas control cells retained their own representations. For the scGPT-based input, we used the precomputed 512-dimensional embeddings stored in X_scGPT. For the RNA-based input, the same matching procedure was applied to gene expression vectors. This computational matching did not imply one-to-one pairing between individual treated and control cells.

#### ATAC-seq

ATAC-seq inputs were matched to the corresponding RNA inputs by experimental background, cell type, and cellular state. For ATAC-seq signal tracks stored as bigWig files, sex chromosomes were excluded, and each autosome was divided into consecutive, non-overlapping 10-kb genomic bins. The mean signal in each bin was calculated from the recorded signal values, weighted by their overlap lengths within the bin. Bins without recorded signals were assigned zero, and terminal bins shorter than 10 kb were retained. At model loading, the bin-level signals were concatenated in chromosome order (chr1-chr22) and log1p-transformed to compress their dynamic range. The resulting vector was processed using adaptive average pooling to obtain 10000 features, with one-dimensional interpolation used when the input contained fewer than 10000 values.

#### Drug SMILES

Drug chemical structures were represented using SMILES strings. Molecular embeddings were precomputed using the frozen ChemBERTa model (ChemBERTa-zinc-base-v1). SMILES sequences were padded or truncated to 128 tokens, with no truncation applied to the NeurIPS and SciPlex3 datasets. The 768-dimensional hidden state of the first token in the final transformer layer was extracted as the molecular representation and cached for subsequent training and inference. Drug identities and chemical structures were obtained from the metadata provided by CRISP.

### Model architecture and prediction pipeline

PolyJuice uses control RNA representations, ATAC-seq chromatin accessibility profiles, drug chemical structures represented by SMILES, and drug doses as inputs. The model consists of a RNA control-state encoder, an ATAC chromatin encoder, a drug-dose encoder, a conditional gating module, and an expression decoder.

#### RNA control-state encoder

The RNA control-state encoder uses a VAE architecture. The encoder maps matched control RNA representations to 256-dimensional latent mean and log-variance vectors. These vectors define a diagonal Gaussian distribution. The log-variance values are passed through a ReLU and clipped to the range [0, 10]. During training, we use reparameterization sampling to represent and get *z_Control_*, and the latent mean is used for deterministic inference.

#### Optional scGPT

The full PolyJuice model uses precomputed scGPT embeddings provided by CRISP. These embeddings are cached before model training, and the scGPT parameters remain frozen throughout training. In the variant without scGPT, matched control gene expression vectors replace the scGPT embeddings, while the remaining model architecture is unchanged.

#### ATAC chromatin encoder

The ATAC chromatin encoder comprises two parallel branches. A global multilayer perceptron (MLP) branch compresses the overall chromatin accessibility signal. The self-attention branch divides the preprocessed 10,000-dimensional ATAC vector into 100 tokens, each containing 100 consecutive features. Each token is linearly projected and combined with a learnable positional embedding, then input into a four-head self-attention block. Token representations are updated through self-attention, residual connections, layer normalization, and a feed-forward network, and aggregated by learnable attention pooling. The outputs of both branches are concatenated and fused through an MLP, to obtain a 256-dimensional chromatin representation *z_ATAC_*.

#### Drug-dose encoder

Drug SMILES use a frozen ChemBERTa model to obtain 768 dimensional molecular embeddings. Each molecular embedding is concatenated with the log1p transformed nonnegative dose, and passed through the drug-dose encoder to form a 256-dimensional representation *z_Drug_*.

#### Conditional gating module

The conditional gating module combines the RNA control-state, drug-condition, and ATAC chromatin representations to generate feature-wise weights for the ATAC latent features. These features are incorporated into the fused representation for the gene expression prediction:

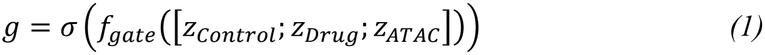

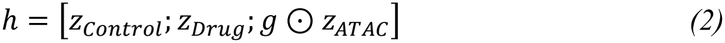

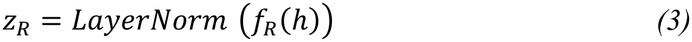

*f*_gate_ and *f_R_* are the gating and response mapping networks. The gating vector *g* is 256-dimensional, with each element ranging from 0 to 1. The fused vector ℎ is 768-dimensional, passed through the response mapping network and layer normalization to obtain the 256-dimensional response representation *z_R_*.

**Expression decoder.** The expression decoder maps the response representation to scores for 128 latent gene programs, which are multiplied by a learnable program-to-gene loading matrix to obtain the gene-program expression component. This component is combined with a state-dependent expression bias and a direct expression correction to form the base prediction. A bounded residual computed from the fused representation is then added to obtain the final predicted expression:

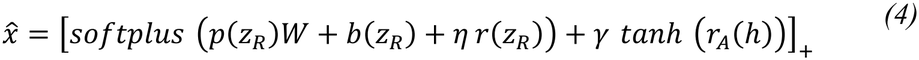

*p*(*z_R_*) is the 128-dimensional gene-program score vector, and *W* is the program-to-gene loading matrix of 128 × G, G is the number of predicted genes. *b* and *r* represent the expression bias and direct expression correction branches, respectively. *η* is fixed at 0.1, the residual amplitude *γ* is parameterized using a sigmoid function and constrained to the range [0, 0.05].

### Training optimization and objectives

#### Multi-stage training

PolyJuice was trained in four stages: ATAC denoising reconstruction, latent representation alignment, perturbation prediction with a frozen ATAC branch, and joint optimization. Model parameters were transferred between successive stages, with a new optimizer initialized at each stage.

The first stage pretrained the ATAC branch through denoising reconstruction. Each feature of the preprocessed 10,000-dimensional ATAC input was independently masked by setting its value to zero with a probability of 0.15. The masked input was encoded into a latent representation, then passed to a reconstruction decoder to recover the original input. Reconstruction loss was defined as the Mean squared error (MSE) between the reconstructed output and the original input before masking, calculated over all features rather than only masked positions. Only the ATAC branch and reconstruction decoder were updated during this stage, using a learning rate of 1 × 10⁻⁴ for 5 epochs.

The second stage aligned ATAC representations with control RNA representations. The control encoder was frozen at its initial parameter values. It encoded control RNA inputs into latent mean vectors. The ATAC branch was then trained to minimize the cosine distance between ATAC representations and the corresponding control RNA latent means. The control encoder remained frozen with dropout disabled, while only the ATAC branch was updated. Alignment was performed for 3 epochs with a learning rate of 5 × 10⁻⁵.

In the third stage, the ATAC branch was frozen, and the model was trained to predict the perturbation gene expression from control RNA, drug and dose, ATAC inputs. The control encoder, drug and dose encoders, ATAC gating components, and expression prediction modules were optimized using the perturbation prediction loss. This stage comprised 5 epochs with a learning rate of 1 × 10⁻⁴.

In the final stage, the ATAC branch was unfrozen for joint optimization with the other perturbation prediction modules. The loss function remained the same as in the third stage. Learning rates were set to 1 × 10⁻⁵ for the ATAC branch and 1 × 10⁻⁴ for the other prediction modules. The reconstruction and representation alignment losses were respectively restricted to the first and second stages.

All four stages used the AdamW optimizer with a weight decay of 1 × 10⁻⁴ and a batch size of 64. The main model dropout rate was 0.2, and the self-attention dropout rate was 0.1. Gradient clipping was applied with a maximum norm of 1. The main fine-tuning stage was limited to 80 epochs, with an early-stopping patience of 20.

#### Training objective

The training objective jointly constrains gene expression reconstruction, differentially expressed (DE) genes, and the predicted expression distribution. To account for the concentration of perturbation responses in a subset of genes, we calculate both whole-gene MSE and MSE over the top 50 DE genes for each sample. Because treated and control cells are not paired individually, an additional distribution-level constraint is imposed using maximum mean discrepancy (MMD) with multiple radial basis function (RBF) kernels, comparing predicted and observed expression distributions within each minibatch. The latent variables are regularized using Kullback-Leibler (KL) divergence, while a cosine embedding loss is applied to fused representations of negative samples. PolyJuice also incorporates a loss that directly measures the correlation of expression changes. For each treated sample, the matched control RNA expression is subtracted from both predicted and observed expression values at DE genes, and the loss is calculated as one minus the Pearson correlation coefficient between the resulting expression changes. The total training objective loss ℒ is defined as:

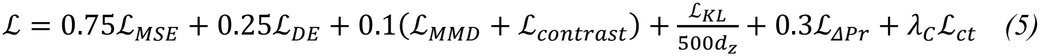

The auxiliary cell-type classification and negative-sample discrimination objectives use the cell-type-specific regularization scheme. The cell-type cross-entropy loss is computed using an auxiliary classifier applied to the fused representations. For MMD, the multi-scale kernel consists of five RBF kernels, with a bandwidth scaling factor of 2 between adjacent kernels.

### Experimental settings and model comparisons

The main benchmark experiments evaluated PolyJuice under a held-out cell-type perturbation setting. We used the preprocessed datasets and official data splits released by CRISP without modifying the train, test, or out-of-distribution (OOD) assignments. For NeurIPS, the train, test, OOD sample counts were 177,100, 43,039, 19,920 for split, 91,051, 19,940, 129,068 for split2, and 137,566, 33,081, 69,412 for split3. The OOD sets contained drug-treated cells from myeloid cells and regulatory T cells in split, B cells and CD4⁺ T cells in split2, and natural killer cells and CD8⁺ T cells in split3. For SciPlex3, the corresponding train, test, OOD sample counts were 283,124, 158,103, 140,550, 350,535, 87,009, 144,233, and 236,578, 57,957, 287,242. In this setting, unseen cell types refer to cell-type backgrounds whose drug-treated samples were held out, rather than backgrounds entirely absent from model inputs. Matched control RNA from these backgrounds could still be used during training or inference.

Ablation experiments included removing scGPT embeddings, excluding ATAC-seq inputs, removing both modalities, and disabling either MMD) loss or cell-type regularization. Each ablation was evaluated using the corresponding data splits, with consistent gene ordering, evaluation conditions, and control definitions.

We also evaluated a setting in which both cell types and drug identities were held out. This setting was analyzed separately from the cell-type-only holdout experiments. Unseen drugs were defined according to the drug lists recorded for each experiment, rather than inferred from random cell-level splits.

### Evaluation metrics

#### PolyJuice

The regression model PolyJuice was evaluated based on condition-averaged gene expression, changes in key responsive genes, and single-cell expression distributions. Evaluation was primarily performed at the cell background-drug condition level. Mean expression profiles were calculated separately for observed treated cells, predicted treated cells, and matched control cells. Observed expression changes were defined as the difference between the mean expression of observed treated cells and matched controls, while predicted expression changes were calculated by subtracting the same control mean from the predicted treated-cell mean. MSE, coefficient of determination (R²), and Pearson correlation were used to assess expression reconstruction, with negative R² values truncated to zero[13]. Pearson correlation and directional accuracy in the expression-change space were used to evaluate perturbation response patterns. These metrics were calculated across all genes and repeated on the same top 50 responsive genes, using consistent control definitions, gene ordering, and gene subsets across methods.

#### PolyJuice-Binary

The binary classification model PolyJuice-Binary was evaluated using the area under the AUC, average precision (AP), accuracy, precision, recall, and F1 score. The classification threshold was fixed at 0.5.

### Cross-species transfer and adaptation

#### Ortholog-aligned transfer

We used the Müller glia drug perturbation dataset GSE239731 as the target domain for human-to-mouse transfer. The human-trained model by NeurIPS dataset with direct control RNA input served as the starting model, with a variant excluding ATAC input used for ablation. Raw mouse RNA counts were normalized to 500,000 counts per cell and log1p-transformed. Expression profiles were mapped to the fixed set of 18,211 human genes using one-to-one human-mouse orthologs. Of these, 11,251 genes were successfully mapped. Unmapped positions were filled with zeros, and a gene-mapping mask was retained. The Ascl1_0uM group was used as the control background, while the NoAscl1_0uM group was excluded. Evaluation was restricted to mapped genes and their associated response-gene subsets. Mouse ATAC data were obtained from P8 Müller glia in GSE137318 (mm9 assembly). Peak-overlap counts were calculated in 10-kb bins across chromosomes 1-19, log1p-transformed, and pooled into a 10,000-dimensional representation. The ATAC data retained mouse genomic coordinates without cross-species mapping of regulatory loci. For zero-shot prediction, the human-trained model was frozen and applied to mouse control RNA and drug conditions, with mouse ATAC additionally provided to the full model. For target-domain adaptation, 5%, 10%, or 20% of the 92 eligible drugs were selected, corresponding to 5, 10, and 19 drugs, respectively. All remaining drugs were held out for evaluation. Drug subsets were sampled independently at each adaptation proportion using random seeds 0, 1, and 2. The full and ATAC-ablated models shared identical drug splits for each proportion and seed. Within each drug-dose condition in the adaptation set, 20% of cells were assigned to validation, except for groups with insufficient samples, which were retained in training.

Adaptation used a decoder-lite strategy. The control encoder, ATAC encoder, and gene-program loading matrix were frozen, while the drug-dose encoder, conditional gating components, and response decoder were updated. The full model also updated its residual parameters. Models were adapted using a learning rate of 3 × 10⁻⁶ and a batch size of 64. The full model was trained for up to 50 epochs with an early-stopping patience of 10, whereas the ATAC-ablated model was trained for up to 10 epochs with a patience of 3. These training budgets were recorded separately. The checkpoint with the lowest adaptation validation loss was selected for each run and evaluated on held-out drugs.

#### Protein branch mapping

For human-to-African green monkey transfer, we used lung tissue single-cell host RNA-seq data from GSE156755. Animal identity and experimental conditions were annotated at the sample level. After removing non-host features, cells expressing fewer than 200 genes and genes detected in fewer than three cells were excluded. Cross-species alignment was performed using shared protein representations to connect the cellular latent spaces of the two species. For each human and African green monkey gene, the longest protein isoform was selected and encoded using the same frozen ESM2 model (esm2_t30_150M_UR50D) to obtain a 640-dimensional representation. Long protein sequences were divided into segments and encoded separately. Residue embeddings were averaged within each segment, and segment representations were aggregated using a residue-count-weighted mean.

The protein encoder selected the 512 most highly expressed genes in each cell as gene tokens. Their protein embeddings were projected into the latent space, with within-cell relative log expression values incorporated into the attention scores. Attention pooling was used to generate cell-level latent means and log variances. The human-trained model with direct RNA input served as a frozen teacher, while the student protein encoder was adapted by aligning control-state latent representations:

### Binary drug-cell response prediction

#### Model inputs and outputs

PolyJuice-Binary uses ATAC-seq chromatin accessibility profiles, drug SMILES as inputs, and outputs the predicted probability of a drug response.

PolyJuice-Binary uses the same ATAC backbone architecture as PolyJuice, combining a global MLP branch with a regional self-attention branch to obtain a 256-dimensional latent representation. The ATAC patch size is set to 50, yielding 200 tokens from the 10,000-dimensional input.

Drug representations are obtained from frozen ChemBERTa embeddings and projected into the same latent space. The ATAC gating weights are computed jointly from the drug and ATAC representations. The classifier predicts drug response using the drug representation, gated ATAC representation, and their element-wise product:

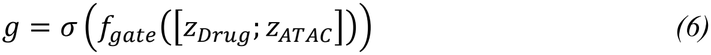

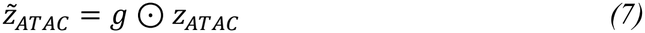

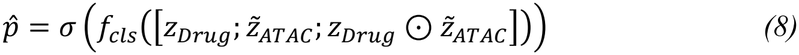

*z_Drug_* and *z_ATAC_* denote the latent drug and chromatin representations, respectively. The function σ denotes the sigmoid activation, ⊙ denotes element-wise multiplication, and square brackets with semicolons indicate vector concatenation. The classifier maps the 768-dimensional fused vector through successive hidden layers of 512 and 256 dimensions, producing a single logit that is converted to a predicted response probability using the sigmoid function.

During training, binary cross-entropy (BCE) loss and ATAC reconstruction loss are jointly optimized. The ATAC reconstruction decoder takes the chromatin representation before gating as input and reconstructs the complete 10,000-dimensional preprocessed ATAC vector. The total loss is defined as:

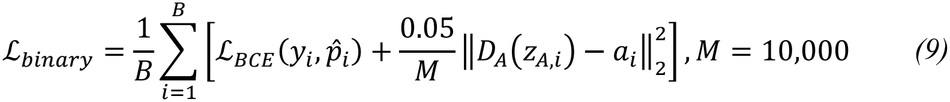

The data were divided into three categories: seen human cell data, unseen human cell data, and cross-species data, including mouse data and cancer cell lines. The seen human cell dataset comprised 6,628 samples, randomly divided into training, validation, and test sets at an approximate ratio of 8:1:1, yielding 5,302, 663, and 663 samples, respectively. The model was trained using the AdamW optimizer with a learning rate of 1 × 10⁻⁴, weight decay of 1 × 10⁻⁴, and batch size of 64. Training was limited to 100 epochs, with an early-stopping patience of 15. The best checkpoint was selected based on validation area under the AUC, and the classification threshold was fixed at 0.5.

### Large-scale drug screening

Large-scale drug screening was performed using a two-stage framework for each cell-line background and drug dose. In the first stage, PolyJuice-Binary was used to select the top 50 drugs with the highest predicted response scores. These candidates were further evaluated using the scGPT-free PolyJuice model trained on SciPlex3, from which the top 20 drugs were selected.

#### Data and preprocessing

Five cancer cell lines were included in the screening: A549, HCT116, SW620, MDA-MB-231, and MHCC97H. ATAC-seq data for the first four cell lines were obtained from the SCAtlas HCL resources OMIX005190 and OMIX005191, while ATAC-seq and RNA-seq data for MHCC97H were obtained from GSE188289. For the available fragment-level data, fragments were assigned to 10-kb autosomal bins based on their midpoints, and the resulting counts were normalized to counts per million (CPM). Precomputed scale calibration factors were then applied. Two file-level ATAC profiles were retained for each of A549 and SW620. For the remaining three cell lines, three pseudo-replicates were generated by partitioning fragments using a deterministic hash of cell barcodes, yielding 13 ATAC input backgrounds in total. These pseudo-replicates were used to assess input sensitivity and were not treated as independent biological replicates. At model loading, the ATAC profiles were log1p-transformed and pooled into 10,000-dimensional representations.

#### Stage 1: Binary drug screening

The first screening stage used PolyJuice-Binary, with ATAC-seq profiles from the five cancer cell lines as the only cell-level biological inputs. This stage comprised 24,128 input records. For each cell line-drug pair, the mean and standard deviation of predicted responses were calculated across the corresponding ATAC backgrounds. Higher mean response scores and lower variability across backgrounds were assigned higher percentile ranks. The binary screening score *S*_1_ was defined as:

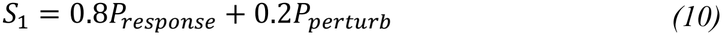

For each cell line, drug-cell background combinations with response standard deviations above the 90th percentile within the corresponding group were excluded. The remaining candidates were ranked, and the top 50 drugs with the highest *S*_1_ predicted responses were selected for the second screening stage according to the predefined ranking and candidate selection criteria.

#### Stage 2: regression drug screening

The second stage used the PolyJuice regression model, with both ATAC-seq and RNA-seq data from the five cancer cell lines as cell-level biological inputs. RNA counts were normalized to 10,000 counts per cell and log1p-transformed in the original gene space. Duplicate input genes were merged before aligning the expression profiles to the fixed set of 5,000 genes defined by the model checkpoint, with missing genes assigned zero expression. For each cell line, up to 256 control cells were used as fixed inputs for candidate prediction. Drug doses were set to 0.001, 0.01, 0.1, and 1.0.

To assess the consistency of predictions across ATAC backgrounds, we calculated pairwise cosine similarities between expression change vectors obtained under different ATAC backgrounds for the same drug and dose. The mean similarity *q*, was converted into a consistency score using:

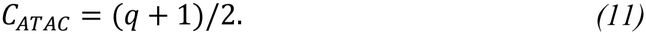

We retained the response percentile *P*_response_, calculated from the full candidate library in the first screening stage. The combined ranking score was defined as:

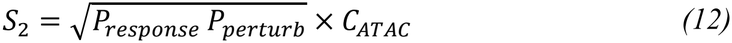

Within each cell line and dose group, the top 20 candidates were retained in descending order of *S*_2_. Combinations satisfying *P*_response_ ≥ 0.95、*P*_perturb_ ≥ 0.75 and *q* ≥ 0.5 were further labelled as model consensus candidates.

### Robotic experimental execution and visual monitoring

#### Action Acquisition and Execution

After model inference, PolyJuice-Agent activates the embodied execution module. The module organises pipetting procedures into reusable task units and coordinates their execution through visual state monitoring. Basic operations, including liquid aspiration, dispensing and pipette tip ejection, are first collected through teleoperation. Robotic arm joint trajectories and hand action events are recorded simultaneously. A library of pipetting actions is then constructed using the start and end frames of each action segment and its task identifier. The *i*-th task unit and the corresponding experimental workflow are defined as follows:

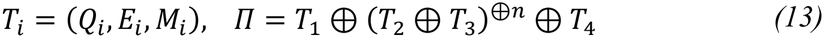

Q_i_ denotes the robotic arm joint trajectory, E_i_ represents the time-stamped hand action events, and M_i_ contains segment information, including the start and end frames and task name. The operator ⊕ denotes sequential execution, and n represents the number of repetitions of an action group. For example, T_1_ to T_4_ represent pipette tip attachment, liquid aspiration, dispensing and tip ejection, respectively. Equation (13) describes a workflow in which a pipette tip is attached, aspiration and dispensing are repeated n times, and the tip is finally ejected. Different pipetting workflows can be assembled from existing task units by adjusting the task order, action grouping and repetition count.

#### VLM Evaluation

Before and after task execution, a vision language model (VLM) uses camera observations and task prompts to assess whether the conditions for the current stage are met and to identify potential risks:

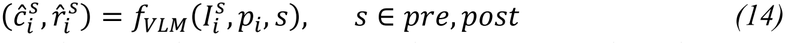

I_i_^s^ denotes the camera image at the current stage, and *p_i_* represents the task prompt. The labels pre and post indicate checks before and after execution, respectively. Before execution, ĉ_i_^s^ = 1 indicates that the preconditions are satisfied. After execution, a value of 1 indicates that the completion conditions are met. The risk flag r̂_i_^s^ = 1 indicates a detected risk, while a value of 0 indicates no detected risk. The system then determines whether each stage check passes as follows:

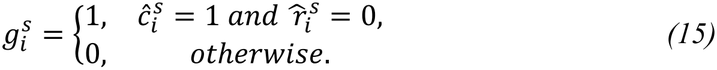

The system initiates the current task only when the precondition check passes. After the action is completed and execution is paused, the system checks the completion status. If the check passes, the system proceeds to the next task. If the preconditions are not met, the system pauses and requests human intervention. If a risk is detected, the workflow is terminated. If the completion conditions are not met, the current task is repeated within a predefined retry limit. The VLM is responsible for task state verification, while the robotic execution module handles low-level motion control. To evaluate visual verification performance, we compared seven large language models using identical images and task prompts. After excluding quality assessment samples, Doubao Seed-2.1-Pro achieved the highest overall accuracy and positive-class F1 scores for precondition assessment, completion assessment and risk detection among the evaluated models.

### Wet-lab experimental validation

#### Cell and Drug Preparation

Human acute myeloid leukaemia OCI-AML-2 cells and human T-cell leukaemia Jurkat E6-1 cells were used to evaluate cellular responses to four antibiotics: tigecycline (Aladdin, E129449), meropenem trihydrate (Aladdin, M166349), linezolid (Aladdin, L126613) and vancomycin (Aladdin, V301569). Stock solutions of tigecycline, linezolid and vancomycin were prepared in dimethyl sulfoxide (DMSO), whereas meropenem trihydrate was dissolved in ultrapure water. Drugs were serially diluted in complete culture medium to final concentrations of 0.15625–10 μM, 37.5–600 μM, 15–240 μM and 3.75–60 μM, respectively. Cells were seeded into 96-well plates at a density of 1 × 10⁴ cells per well and cultured for 24 h before drug treatment. Untreated and corresponding vehicle controls were included.

#### CCK-8 cell viability assay

Cellular responses were assessed using the Cell Counting Kit-8 (CCK-8; ShareBio, Shanghai, China) at 48 and 72 h after drug treatment. Following incubation with the CCK-8 reagent, absorbance at 450 nm was measured using a microplate reader. Untreated cells, vehicle controls and cell-free medium blanks were included. Assay signals were normalised to those of untreated cells to generate concentration–response curves.

#### Cell-free assessment of CCK-8 assay interference

To investigate drug-associated interference with the CCK-8 assay, tigecycline (10 μM), meropenem (600 μM), linezolid (240 μM) and vancomycin (60 μM) were incubated with the CCK-8 reagent in cell-free culture medium. Absorbance was measured as described above and compared with that of corresponding drug-free controls to assess cell-independent contributions to the assay signal.

#### Calcein-AM/PI fluorescence assay for live and dead cells

To independently assess cellular responses to meropenem, OCI-AML-2 and Jurkat E6-1 cells were stained using a Calcein-AM/PI Live/Dead Cell Double Staining Kit (Yeasen, 40747ES76) following treatment with meropenem (600 μM). Untreated and ethanol-treated cells served as controls. Fluorescence staining was performed according to the manufacturer’s instructions. Calcein-AM labelled viable cells with intracellular esterase activity and intact cell membranes, whereas PI labelled cells with compromised membrane integrity. Green and red fluorescence images were acquired using a fluorescence microscope. Fluorescence patterns and cell abundance were qualitatively compared across treatment groups to complement the CCK-8 measurements.

### Computational environment

All the experiments are conducted on an NVIDIA GeForce RTX 4090 GPU with 24 GB of memory, using Python 3.10.19 and PyTorch 2.9.1 with CUDA 12.8.

The embodied experimental platform consists of an AgileX NERO seven-degree-of-freedom robotic arm, a Gaia Hand 20 dexterous hand and a host computer. The dexterous hand is mounted at the end of the robotic arm to hold and operate a single-channel pipette. Experimental consumables include 96-well plates, pipette tip boxes and 15 mL centrifuge tubes. The robotic arm and dexterous hand work together to perform tip attachment, liquid aspiration, dispensing into wells and tip disposal.

## Data availability

The public data used in this study are available from the following resources. The NeurIPS single-cell drug perturbation dataset was obtained from the Kaggle Open Problems-Single-Cell Perturbations competition. The SciPlex3 single-cell drug perturbation dataset was obtained from GEO under accession GSE139944 (GSM4150378). The analyses used the preprocessed versions publicly provided by ml4bio/CRISP. ATAC-seq used for model training and evaluation of PolyJuice were obtained from [EpiMap](https://compbio.mit.edu/epimap/).

Different ATAC conditions analysis: LUAD ATAC-seq data were obtained from the [TCGA pan-cancer chromatin accessibility resource](https://gdc.cancer.gov/about-data/publications/ATACseq-AWG). ATAC-seq for normal lung tissue and left ventricular tissue at three ages were obtained from [EpiMap](https://compbio.mit.edu/epimap/). Functional enrichment analysis: The Hallmark and C2 canonical pathway gene sets were obtained from [MSigDB](https://www.gsea-msigdb.org/gsea/msigdb), version 2026.1.Hs.

Cross-species: RNA-seq from drug perturbation experiments in mouse Müller glia were obtained from GSE239731 (GSM7670615). ATAC-seq were obtained from [GSE137318](https://www.ncbi.nlm.nih.gov/geo/query/acc.cgi?acc=GSE239731) (GSM4075341). African green monkey lung single-cell RNA-seq data used by PolyJuice-Protein were obtained from GSE156755 (GSM4743527-GSM4743536). Human-mouse ortholog annotations and reference protein sequences for humans and African green monkeys were obtained from [Ensembl](https://www.ensembl.org/). The protein sequences corresponded to the GRCh38 and ChlSab1.1 reference assemblies.

PolyJuice-Binary: Drug-cell association records were obtained from [CeDR Atlas](https://ngdc.cncb.ac.cn/cedr/). ATAC-seq for human cells and cancer cell lines used for model training and evaluation were obtained from [EpiMap](https://compbio.mit.edu/epimap/). Mouse ATAC-seq used for binary prediction were obtained from GSE111586, with files downloaded from the [Mouse ATAC Atlas](https://shendurelab.github.io/mouse-atac/data/).

Large-scale screening: ATAC-seq and RNA-seq or A549, HCT116, SW620 and MDA-MB-231 were obtained from the SCAtlas HCL human cell line atlas under accessions OMIX005190 and OMIX005191. ATAC-seq and RNA data for MHCC97H were obtained from GSE188289 (GSM5676994, GSM5676998). Baseline gene expression profiles, cell line annotations and PRISM drug viability screening data used for transfer learning and drug sensitivity evaluation were obtained from the [DepMap public data portal](https://depmap.org/portal/data_page/). Chemical structures and drug annotations for candidate compounds used in large-scale screening were obtained from [DrugCentral](https://www.drugcentral.org/) and [DrugBank](https://www.ncbi.nlm.nih.gov/geo/query/acc.cgi?acc=GSE146252).

Antibiotic response prediction: ATAC-seq for the Jurkat and OCI-AML-2 backgrounds were obtained from GSE129086 (GSM3693103) and GSE146252 (GSM4368933, GSM4368934, GSM4368935).

## Code availability

The source data and code for PolyJuice are available on GitHub at https://github.com/chencc-11/polyjuice.

## Author contributions

Z.L. conceived the study, designed the overall workflow, coordinated the experimental analyses, curated and selected the datasets, and contributed to visualization and downstream analyses. C.C. performed data preprocessing and curation, model training, visualization and downstream analyses. Z.D. developed the embodied AI agent and conducted the robotic experiments. X.W. supervised the CCK-8 and fluorescence experiments and conducted preliminary experiments. Z.L., C.C., X.C. and J.Z. assisted with the deployment of the embodied AI agent and the execution of wet-lab experiments. Q.Z. contributed to single-cell analyses. M.P. and T.X. contributed to the development of embodied intelligence algorithms. D.Z. contributed to the design of the embodied-agent workflow and the conceptualization of the coding-agent approach. Q.W. established the experimental environment integrating wet-lab and embodied systems, designed the embodied wet-lab workflow and contributed to the interpretation of experimental results. Z.L., C.C., Z.D. and Q.W. jointly wrote and revised the manuscript. D.Z. and Z.W. provided critical feedback and contributed to manuscript revision and validation.

## References

1. Srivatsan, S.R., et al., Massively multiplex chemical transcriptomics at single-cell resolution. Science, 2020. 367(6473): p. 45–51.

2. Alsaed, B., et al., Intratumor heterogeneity of EGFR expression mediates targeted therapy resistance and formation of drug tolerant microenvironment. Nature communications, 2025. 16(1): p. 28.

3. Hansen, J., et al., Multiscale mapping of transcriptomic signatures for cardiotoxic drugs. Nature communications, 2024. 15(1): p. 7968.

4. Van de Sande, B., et al., Applications of single-cell RNA sequencing in drug discovery and development. Nature reviews Drug discovery, 2023. 22(6): p. 496–520.

5. Baysoy, A., et al., The technological landscape and applications of single-cell multi-omics. Nature Reviews Molecular Cell Biology, 2023. 24(10): p. 695–713.

6. Dini, A., et al., A multiplex single-cell RNA-Seq pharmacotranscriptomics pipeline for drug discovery. Nature Chemical Biology, 2025. 21(3): p. 432–442.

7. Oren, Y., et al., Cycling cancer persister cells arise from lineages with distinct programs. Nature, 2021. 596(7873): p. 576–582.

8. Liu, N., et al., Scalable, compressed phenotypic screening using pooled perturbations. Nature biotechnology, 2025. 43(8): p. 1324–1336.

9. Wong, F., et al., Discovery of a structural class of antibiotics with explainable deep learning. Nature, 2024. 626(7997): p. 177–185.

10. Lotfollahi, M., F.A. Wolf, and F.J. Theis, scGen predicts single-cell perturbation responses. Nature methods, 2019. 16(8): p. 715–721.

11. Lotfollahi, M., et al., *Predicting cellular responses to complex perturbations in high-throughput screens*. Molecular systems biology, 2023. 19(6): p. MSB202211517.

12. Hetzel, L., et al., Predicting cellular responses to novel drug perturbations at a single-cell resolution. Advances in Neural Information Processing Systems, 2022. 35: p. 26711–26722.

13. Wang, Y., et al., Predicting drug responses of unseen cell types through transfer learning with foundation models. Nature Computational Science, 2026. 6(1): p. 39–52.

14. Feng, J., et al., A knowledge-driven framework for predicting single-cell responses for unprofiled drugs. Nature Machine Intelligence, 2026: p. 1–14.

15. Adduri, A.K., et al., Predicting cellular responses to perturbation across diverse contexts with State. Cell, 2026. 189(19): p. 5914–5931. e20.

16. Bunne, C., et al., Learning single-cell perturbation responses using neural optimal transport. Nature methods, 2023. 20(11): p. 1759–1768.

17. Li, L., et al., A systematic comparison of single-cell perturbation response prediction models. Science Advances, 2026. 12(37): p. eaed3414.

18. Way, G.P., et al., *Morphology and gene expression profiling provide complementary* information *for mapping cell state*. Cell systems, 2022. 13(11): p. 911–923. e9.

19. Tan, L., et al., Tackling assay interference associated with small molecules. Nature Reviews Chemistry, 2024. 8(5): p. 319–339.

20. Tummino, T.A., et al., Drug-induced phospholipidosis confounds drug repurposing for SARS-CoV-2. Science, 2021. 373(6554): p. 541–547.

21. Dama, A.C., et al., BacterAI maps microbial metabolism without prior knowledge. Nature Microbiology, 2023. 8(6): p. 1018–1025.

22. Bertaux, F., et al., Enhancing bioreactor arrays for automated measurements and reactive control with ReacSight. Nature communications, 2022. 13(1): p. 3363.

23. Angers, K., et al., RoboCulture enables modular robotic plate-based cell automation. Cell Reports Physical Science, 2026. 7(7).

24. Dettinger, P., et al., Open-source personal pipetting robots with live-cell incubation and microscopy compatibility. Nature Communications, 2022. 13(1): p. 2999.

25. Avci, M.B., et al., An integrated platform for liquid handling and cell imaging in life science applications. Nature Communications, 2025. 16(1): p. 11521.

26. Diosdi, A., et al., HCS-3DX, a next-generation AI-driven automated 3D-oid high-content screening system. Nature Communications, 2025. 16(1): p. 8897.

27. Tellechea-Luzardo, J., et al., Fast biofoundries: coping with the challenges of biomanufacturing. Trends in biotechnology, 2022. 40(7): p. 831–842.

28. Kim, H., et al., Abstraction hierarchy to define biofoundry workflows and operations for interoperable synthetic biology research and applications. Nature communications, 2025. 16(1): p. 6056.

29. Piran, Z., et al., Disentanglement of single-cell data with biolord. Nature Biotechnology, 2024. 42(11): p. 1678–1683.

30. Chiron, D., et al., Cell-cycle reprogramming for PI3K inhibition overrides a relapse-specific C481S BTK mutation revealed by longitudinal functional genomics in mantle cell lymphoma. Cancer discovery, 2014. 4(9): p. 1022–1035.

31. Shortt, J., et al., Combined inhibition of PI3K-related DNA damage response kinases and mTORC1 induces apoptosis in MYC-driven B-cell lymphomas. Blood, The Journal of the American Society of Hematology, 2013. 121(15): p. 2964–2974.

32. Shostak, K., et al., MDM2 restrains estrogen-mediated AKT activation by promoting TBK1-dependent HPIP degradation. Cell Death & Differentiation, 2014. 21(5): p. 811–824.

33. Bailey, S.T., et al., Estrogen receptor prevents p53-dependent apoptosis in breast cancer. Proceedings of the National Academy of Sciences, 2012. 109(44): p. 18060–18065.

34. Wang, C., et al., Extensive epigenomic integration of the glucocorticoid response in primary human monocytes and in vitro derived macrophages. Scientific reports, 2019. 9(1): p. 2772.

35. Yang, H., et al., Stress–glucocorticoid–TSC22D3 axis compromises therapy-induced antitumor immunity. Nature medicine, 2019. 25(9): p. 1428–1441.

36. Tresenrider, A., et al., A multiplexed, single-cell sequencing screen identifies compounds that increase neurogenic reprogramming of murine Muller glia. Elife, 2024. 12: p. RP92091.

37. Speranza, E., et al., Single-cell RNA sequencing reveals SARS-CoV-2 infection dynamics in lungs of African green monkeys. Science translational medicine, 2021. 13(578): p. eabe8146.

38. Vermillion, M.S., et al., Inhaled remdesivir reduces viral burden in a nonhuman primate model of SARS-CoV-2 infection. Science translational medicine, 2021. 14(633): p. eabl8282.

39. Wang, Y.-Y., et al., CeDR Atlas: a knowledgebase of cellular drug response. Nucleic acids research, 2022. 50(D1): p. D1164–D1171.

40. Boix, C.A., et al., Regulatory genomic circuitry of human disease loci by integrative epigenomics. Nature, 2021. 590(7845): p. 300–307.

41. Avram, S., et al., DrugCentral 2021 supports drug discovery and repositioning. Nucleic acids research, 2021. 49(D1): p. D1160–D1169.

42. Fatima, I., et al., Albendazole inhibits colon cancer progression and therapy resistance by targeting ubiquitin ligase RNF20: Translational Therapeutics. British journal of cancer, 2024. 130(6): p. 1046–1058.

43. Wu, Y., et al., Metformin impairs breast cancer growth through the inhibition of PRMT6. Advanced Science, 2026. 13(8): p. e08525.

44. Ghandi, M., et al., Next-generation characterization of the cancer cell line encyclopedia. Nature, 2019. 569(7757): p. 503–508.

45. Corsello, S.M., et al., Discovering the anticancer potential of non-oncology drugs by systematic viability profiling. Nature cancer, 2020. 1(2): p. 235–248.

46. Knox, C., et al., DrugBank 6.0: the DrugBank knowledgebase for 2024. Nucleic acids research, 2024. 52(D1): p. D1265–D1275.

47. Kurzeder, C., et al., Digoxin for reduction of circulating tumor cell cluster size in metastatic breast cancer: a proof-of-concept trial. Nature Medicine, 2025. 31(4): p. 1120–1124.

48. Metge, B.J., et al., Targeting EMT using low-dose Teniposide by downregulating ZEB2-driven activation of RNA polymerase I in breast cancer. Cell Death & Disease, 2024. 15(5): p. 322.

49. Škrtić, M., et al., Inhibition of mitochondrial translation as a therapeutic strategy for human acute myeloid leukemia. Cancer cell, 2011. 20(5): p. 674–688.

50. Shao, Q., et al., T cell toxicity induced by tigecycline binding to the mitochondrial ribosome. Nature Communications, 2025. 16(1): p. 4080.

51. Semisch, A. and A. Hartwig, Copper ions interfere with the reduction of the water-soluble tetrazolium salt-8. Chemical research in toxicology, 2014. 27(2): p. 169–171.

