## Supplementary Information for "PolyJuice: an Embodied AI Agent for Cellular Pharmacology with Minimal Laboratory Retrofitting"

### Supplementary Materials

#### Supplementary Tables

Supplementary Table 1. Distribution of the NeurIPS dataset

| cell_type | B cells | Myeloid cells | NK cells | T cells CD4+ | T cells CD8+ | T regulatory cells |
|---|---|---|---|---|---|---|
| **split** | | | | | | |
| ood | 0 | 11264 | 0 | 0 | 0 | 7418 |
| test | 2217 | 0 | 10675 | 22849 | 2849 | 0 |
| train | 8863 | 0 | 42703 | 91344 | 11415 | 0 |
| **split2** | | | | | | |
| ood | 11080 | 0 | 0 | 114193 | 0 | 0 |
| test | 0 | 2253 | 10684 | 0 | 2854 | 1491 |
| train | 0 | 9011 | 42694 | 0 | 11410 | 5927 |
| **split3** | | | | | | |
| ood | 0 | 0 | 53378 | 0 | 14264 | 0 |
| test | 2214 | 2253 | 0 | 22846 | 0 | 1491 |
| train | 8866 | 9011 | 0 | 91347 | 0 | 5927 |

Supplementary Table 2. Detailed results of comparison with other methods

| | top 50 DE $R^2$ | | | top 50 DE PrΔ | | |
|---|---|---|---|---|---|---|
| | split | split2 | split3 | split | split2 | split3 |
| **PolyJuice** | **0.2412** | **0.9276** | **0.4775** | **0.6618** | 0.7832 | **0.712** |
| **crisp** | 0.23 | **0.93** | 0.45 | 0.66 | **0.8** | 0.63 |
| **CellOT** | 0.2 | 0.71 | 0.44 | 0.55 | 0.31 | 0.61 |
| **scGen** | 0.22 | 0.69 | 0.39 | 0.52 | 0.29 | 0.54 |
| **Biolord** | 0.21 | 0.85 | 0.38 | 0.55 | 0.47 | 0.46 |
| **chemCPA** | 0.19 | 0.81 | 0.32 | 0.45 | 0.52 | 0.17 |
| **CPA** | 0.19 | 0.81 | 0.32 | 0.45 | 0.48 | 0.19 |

Supplementary Table 3. Ablations on all NeurIPS dataset splits.

| | top 50 DE $R^2$ | | | top 50 DE PrΔ | | | top 50 DE MSE | | |
|---|---|---|---|---|---|---|---|---|---|
| | split | split2 | split3 | split | split2 | split3 | split | split2 | split3 |
| **PolyJuice** | **0.2412** | 0.9276 | **0.4775** | **0.6618** | 0.7832 | **0.712** | 0.4636 | 0.2120 | 0.2017 |
| **w/o scGPT** | 0.2394 | **0.9375** | 0.4693 | 0.6523 | **0.8314** | 0.6725 | **0.4635** | **0.1555** | **0.1948** |
| **w/o MMD** | 0.2347 | 0.9335 | 0.4567 | 0.6329 | 0.7400 | 0.6665 | 0.4883 | 0.1888 | 0.2237 |
| **w/o CT** | 0.2210 | 0.9098 | 0.4623 | 0.5588 | 0.8134 | 0.6659 | 0.5406 | 0.2339 | 0.2168 |
| **w/o ATAC** | 0.2322 | 0.9258 | 0.4706 | 0.6267 | 0.7629 | 0.7031 | 0.5111 | 0.2229 | 0.2247 |

Supplementary Table 4. Detailed separation metrics of predicted DMSO and drug-treated states in normal lung and LUAD tissues.

| drug | state | ARI | AMI | NMI | HOM | Disease_ASW | Graph_Connectivity | Cell_ASW |
|---|---|---|---|---|---|---|---|---|
| DMSO | DMSO | 0.0019 | 0.0385 | 0.0388 | 0.0224 | 0.7483 | 1 | 0.4861 |
| Cisplatin | Drug | 0.7726 | 0.7271 | 0.7271 | 0.7233 | 0.8222 | 1 | 0.5613 |
| Erlotinib | Drug | 0.6248 | 0.6075 | 0.6075 | 0.5978 | 0.7905 | 1 | 0.5765 |
| Gefitinib | Drug | 0.6232 | 0.6063 | 0.6063 | 0.5966 | 0.7920 | 1 | 0.5777 |
| Selumetinib | Drug | 0.6240 | 0.6069 | 0.6069 | 0.5972 | 0.8086 | 1 | 0.5670 |

Supplementary Table 5. Detailed separation metrics of predicted DMSO and drug-treated states for four compounds across three age groups (fetal, child and adult).

| drug | state | ARI | AMI | NMI | HOM | Age_ASW | Graph_Connectivity | Cell_ASW |
|---|---|---|---|---|---|---|---|---|
| DMSO | DMSO | 0.0699 | 0.0646 | 0.0656 | 0.0622 | 0.5111 | 0.9994 | 0.4929 |
| Captopril | Drug | 0.2228 | 0.2383 | 0.2392 | 0.2207 | 0.5303 | 0.9994 | 0.5146 |
| Eplerenone | Drug | 0.1749 | 0.1604 | 0.1613 | 0.1479 | 0.5354 | 1 | 0.4789 |
| Ivabradine | Drug | 0.1676 | 0.1500 | 0.1509 | 0.1394 | 0.5328 | 0.9989 | 0.4868 |
| Propranolol | Drug | 0.1600 | 0.1391 | 0.1400 | 0.1316 | 0.5289 | 0.9994 | 0.4850 |

Supplementary Table 6. Detailed results of zero-shot and few-shot adaptation with and without ATAC on mouse Müller glia.

| adaptation_pct | model | seed | top 50 DE $R^2$ | top 50 DE PrΔ | top 50 DE MSE |
|---|---|---|---|---|---|
| 5 | ATAC | 0 | 0.004121 | 0.389182 | 3.356812 |
| 5 | no-ATAC | 0 | 0 | 0.282623 | 5.404181 |
| 5 | ATAC | 1 | 0.00023 | 0.375629 | 3.505557 |
| 5 | no-ATAC | 1 | 0 | 0.287431 | 5.471936 |
| 5 | ATAC | 2 | 0 | 0.284277 | 4.657646 |
| 5 | no-ATAC | 2 | 0.000363 | 0.284615 | 5.52056 |
| 10 | ATAC | 0 | 0.053708 | 0.434716 | 2.294827 |
| 10 | no-ATAC | 0 | 0 | 0.285676 | 4.86742 |
| 10 | ATAC | 1 | 0.075256 | 0.431573 | 2.161136 |
| 10 | no-ATAC | 1 | 0 | 0.289582 | 4.740315 |
| 10 | ATAC | 2 | 0.021075 | 0.421454 | 2.665849 |
| 10 | no-ATAC | 2 | 5.60E-05 | 0.291405 | 4.981699 |
| 20 | ATAC | 0 | 0.313387 | 0.564698 | 1.657151 |
| 20 | no-ATAC | 0 | 0 | 0.31756 | 4.597782 |
| 20 | ATAC | 1 | 0.240461 | 0.516577 | 1.637984 |

| | | | | | |
|---|---|---|---|---|---|
| 20 | no-ATAC | 1 | 0 | 0.303931 | 4.537488 |
| 20 | ATAC | 2 | 0.352178 | 0.585489 | 1.394704 |
| 20 | no-ATAC | 2 | 0 | 0.325216 | 4.194525 |
| 0 | ATAC | N/A | 0 | 0.267516 | 5.934436 |
| 0 | no-ATAC | N/A | 0.00139 | 0.282595 | 5.39666 |

Supplementary Table 7. Detail results of PolyJuice-Protein predictions for myeloid cells from four monkeys under two drug perturbations.

| animal | drug | norm_dist_control |
|---|---|---|
| AGM3 | vehicle | 1 |
| AGM4 | vehicle | 1 |
| AGM5 | vehicle | 1 |
| AGM6 | vehicle | 1 |
| **mean** | **vehicle** | **1** |
| AGM3 | Colforsin | 1.315012 |
| AGM4 | Colforsin | 2.048178 |
| AGM5 | Colforsin | 1.161704 |
| AGM6 | Colforsin | 3.078156 |
| **mean** | **Colforsin** | **1.90076** |
| AGM3 | Remdesivir | 0.588691 |
| AGM4 | Remdesivir | 0.927224 |
| AGM5 | Remdesivir | 0.644286 |
| AGM6 | Remdesivir | 1.470932 |
| **mean** | **Remdesivir** | **0.907783** |

Supplementary Table 8. Data distribution across all datasets.

| species | all | cell_type | label = 0 | label = 1 | drugs |
|---|---|---|---|---|---|
| cancer | 1855 | 17 | 949 | 906 | 302 |
| human | 6628 | 14 | 3314 | 3314 | 1763 |
| human(unseen) | 1968 | 4 | 984 | 984 | 1288 |
| mouse | 4564 | 7 | 2282 | 2282 | 1516 |

Supplementary Table 9. Cell type counts in the cancer dataset.

| cell_type | counts |
|---|---|
| A549 | 155 |
| CAKI2 | 101 |
| DAOY | 88 |
| HCT116 | 137 |
| HT1080 | 51 |
| LNCAPCLONEFGC | 70 |

| | |
| --- | --- |
| MCF7 | 140 |
| MDA-MB-231 | 159 |
| MHCC97H | 103 |
| NCIH226 | 121 |
| NCIH460 | 126 |
| PANC1 | 104 |
| PC3 | 100 |
| SJSA1 | 71 |
| SKMEL5 | 72 |
| SW620 | 151 |
| T47D | 106 |
| **ALL** | **1855** |

Supplementary Table 10. Cell type counts in the human dataset.

| cell_type | counts |
| --- | --- |
| adipocyte | 612 |
| astrocyte | 172 |
| bcell | 1032 |
| cd14monocyte | 970 |
| keratinocyte | 920 |
| kidneyepithelial | 508 |
| lungendothelial | 72 |
| mammarystem | 112 |
| nkcell | 932 |
| prostateepithelial | 102 |
| skinendothelial | 134 |
| skinfibroblast | 86 |
| tcell | 618 |
| treg | 358 |
| **ALL** | **6628** |

Supplementary Table 11. Cell type counts across four unseen human datasets.

| cell_type | counts |
| --- | --- |
| boneepithelial | 26 |
| myocytes | 560 |
| neutrophils | 360 |
| skeletalmuscle | 1022 |
| **ALL** | **1968** |

Supplementary Table 12. Cell type counts in the mouse dataset

| cell_type | counts |
| --- | --- |
| Bcells | 936 |
| Dendriticcells | 470 |
| Hepatocytes | 296 |
| Macrophages | 980 |
| Monocytes | 536 |
| NKcells | 598 |
| Tcells | 748 |
| **ALL** | **4564** |

Supplementary Table 13. Detail results of PolyJuice-Binary performance across seen and unseen human, mouse and cancer cell types. Metrics are averaged across seeds 0, 1 and 42.

| dataset | AUC | Accuracy | F1 | Precision | Recall |
| --- | --- | --- | --- | --- | --- |
| Human-seen | 0.835 | 0.762 | 0.740 | 0.817 | 0.677 |
| Human-unseen | 0.781 | 0.720 | 0.692 | 0.770 | 0.628 |
| Mouse-zeroshot | 0.783 | 0.724 | 0.691 | 0.787 | 0.617 |
| Cancer-zeroshot | 0.887 | 0.816 | 0.820 | 0.784 | 0.859 |

Supplementary Table 14. Detail results of comparison of seven VLMs in assessing action completion at each task step.

| model | Precondition F1 | Completion F1 | Risk F1 | Overall accuracy |
| --- | --- | --- | --- | --- |
| Doubao Seed-2.1-Pro | 0.78 | 0.72 | 0.57 | 0.72 |
| Qwen3.8-Max | 0.67 | 0.72 | 0.12 | 0.64 |
| GLM-5.3-FlashX | 0.61 | 0.68 | 0.46 | 0.62 |
| Qwen3-VL-Plus | 0.54 | 0.48 | 0.33 | 0.56 |
| Kimi-K2.6 | 0.52 | 0.52 | 0.41 | 0.56 |
| Qwen3.8-27B | 0.61 | 0.56 | 0.00 | 0.55 |
| Qwen3.8-Flash | 0.63 | 0.54 | 0.11 | 0.53 |

Supplementary Table 15. Ranking of molecular structures similar to linezolid in the ChemBERTa embedding space.

| Rank | ChemBERTa neighbor drug | Cosine similarity to Linezolid | label=0 count | label=1 count |
| --- | --- | --- | --- | --- |

| | | | | |
|---|---|---|---|---|
| 1 | Clopamide | 0.814245 | 0 | 11 |
| 2 | DL-PPMP | 0.811681 | 0 | 6 |
| 3 | Monastrol | 0.809652 | 0 | 3 |
| 4 | monastrol | 0.809652 | 5 | 0 |
| 5 | Trimethobenzamide | 0.799596 | 0 | 2 |
| 6 | rofecoxib | 0.789365 | 8 | 0 |
| 7 | mebeverine | 0.789178 | 4 | 0 |
| 8 | Flucloxacillin | 0.786796 | 0 | 1 |
| 9 | SC-58125 | 0.784077 | 4 | 9 |
| 10 | Sulpiride | 0.783857 | 0 | 2 |

#### Supplementary Figures

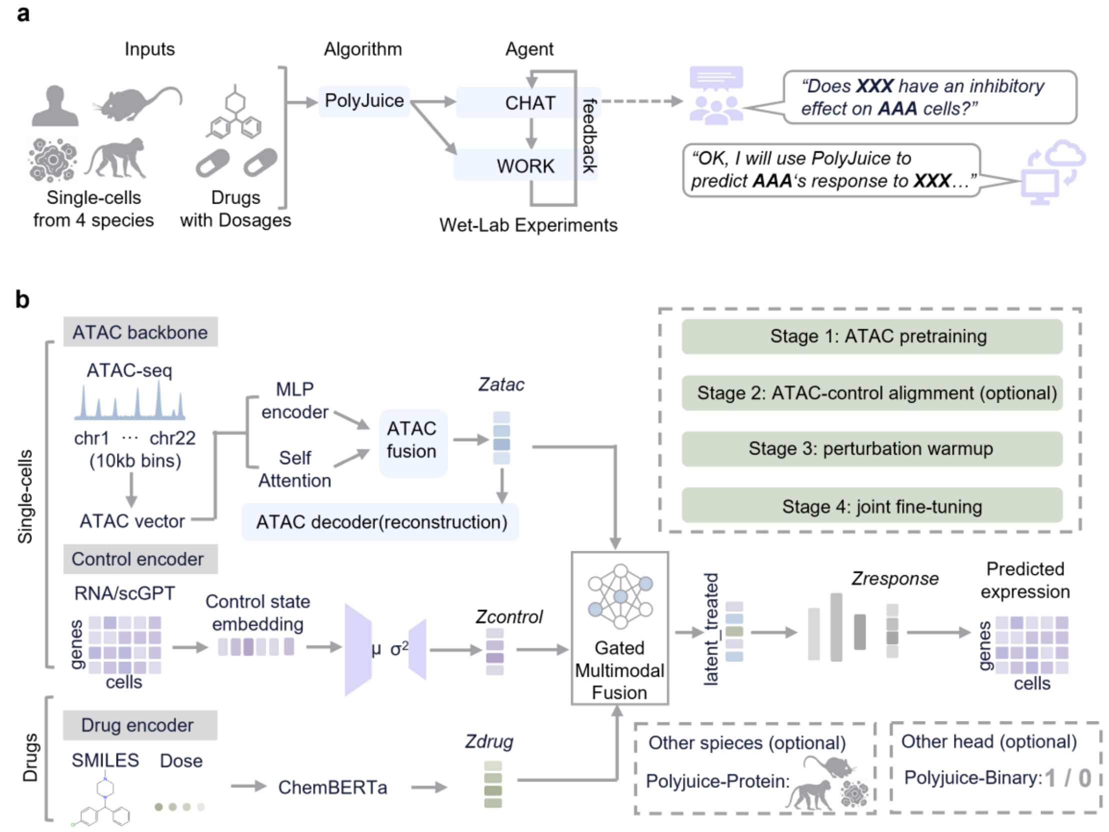



**Supplementary Fig 1. Overview of the PolyJuice framework, model architecture and multistage training strategy.**

**(a)** Overview of the inputs, interactions and task execution workflow of PolyJuice. PolyJuice supports four cellular contexts: human, mouse, African green monkey and human cancer cell lines. Through conversational and work modes with feedback mechanisms, the agent connects natural language queries, model analysis and experimental tasks.

**(b)** Model architecture and multistage training strategy. ATAC-seq signals are encoded in 10 kb bins across autosomes and integrated through MLP and self-attention branches to generate chromatin accessibility representations. RNA expression or scGPT-derived embeddings of untreated cells are mapped to the latent space of basal cellular states through the control encoder. Drug SMILES are encoded by ChemBERTa and combined with dosage information to generate drug representations. The model integrates these representations to predict gene expression after drug treatment. Training comprises four stages: ATAC pretraining, optional alignment between ATAC and control states, perturbation prediction warm-up and joint fine-tuning. PolyJuice also provides complementary model extensions, including PolyJuice-Protein and PolyJuice-Binary.

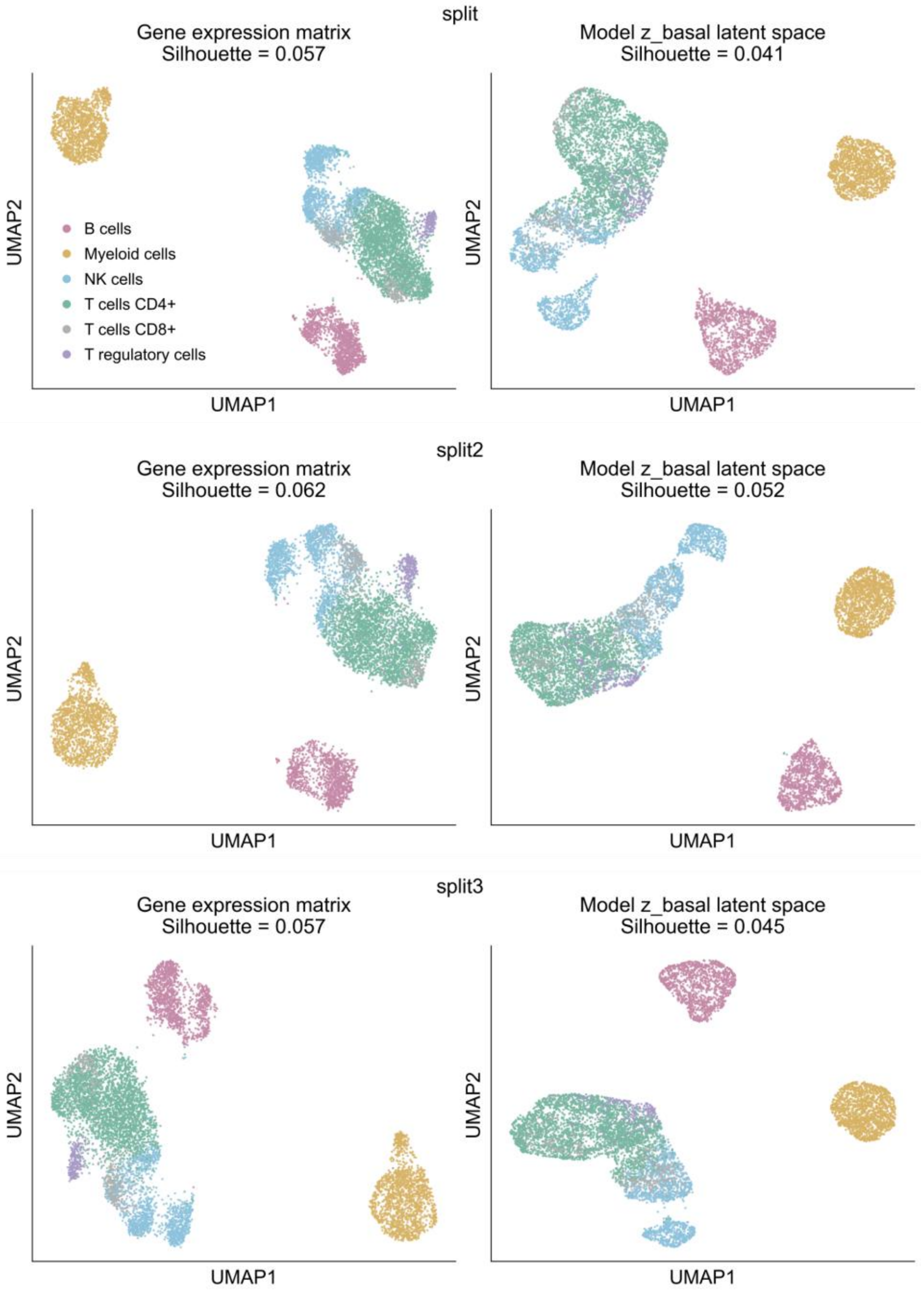


**Supplementary Fig 2. Comparison of gene expression space and latent space of**

**basal cellular states across three data splits.**

For each of split, split2 and split3, 8,000 control cells were randomly sampled from the training set. The left column shows UMAP projections of gene expression matrices, and the right column shows UMAP projections of the corresponding basal cellular state representations learned by the model. Each point represents a cell, with colours distinguishing B cells, myeloid cells, NK cells, $CD4^+$ T cells, $CD8^+$ T cells and regulatory T cells. Silhouette scores were calculated based on cell type labels using cosine distance in the reduced feature space used as input for UMAP. Across the three splits, the silhouette scores were 0.057, 0.062 and 0.057 for gene expression representations and 0.041, 0.052 and 0.045 for latent representations.

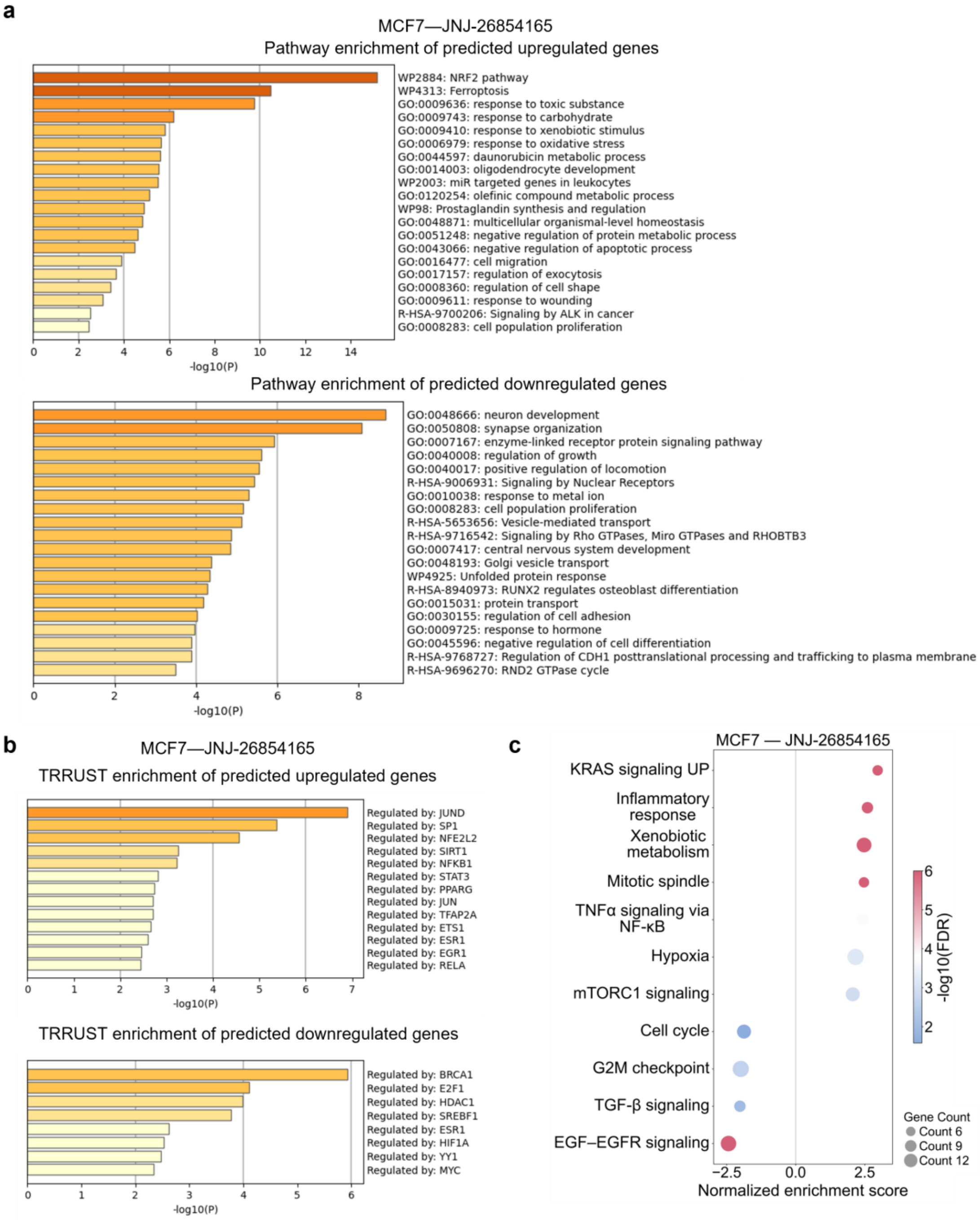

**Supplementary Fig 3. Functional and regulatory enrichment of predicted transcriptional responses to JNJ-26854165 in MCF7 cells.**

The 100 most upregulated and 100 most downregulated genes were selected based on the difference in mean expression between the predicted treatment and control groups for Metascape analysis.

**(a)** Pathway and biological process enrichment of predicted upregulated and downregulated genes, showing representative terms from each enrichment cluster. Upregulated genes were mainly associated with NRF2-related pathways and oxidative stress responses, whereas downregulated genes were enriched in nuclear receptor, ESR-mediated and ERBB-related signaling pathways.

**(b)** Enrichment of TRRUST transcription factor target gene sets for the corresponding gene lists. The whole human genome was used as the background. The horizontal axis represents $-\log_{10}(P)$, with longer bars and darker colours indicating smaller nominal P values.

**(c)** Additional results of predicted transcriptional responses to JNJ-26854165 in MCF7 cells. Eleven additional gene sets beyond the six representative gene sets are shown. GSEA was performed between 256 predicted perturbed profiles and 256 control profiles using the signal-to-noise statistic and 1,000 phenotype-based permutations. Circle position indicates the normalized enrichment score (NES), with positive and negative values indicating positive and negative enrichment, respectively. Colour intensity represents $-\log_{10}(\text{FDR q-value})$, and circle size indicates the number of leading-edge genes. FDR q-values were floored at $10^{-6}$ for colour mapping.

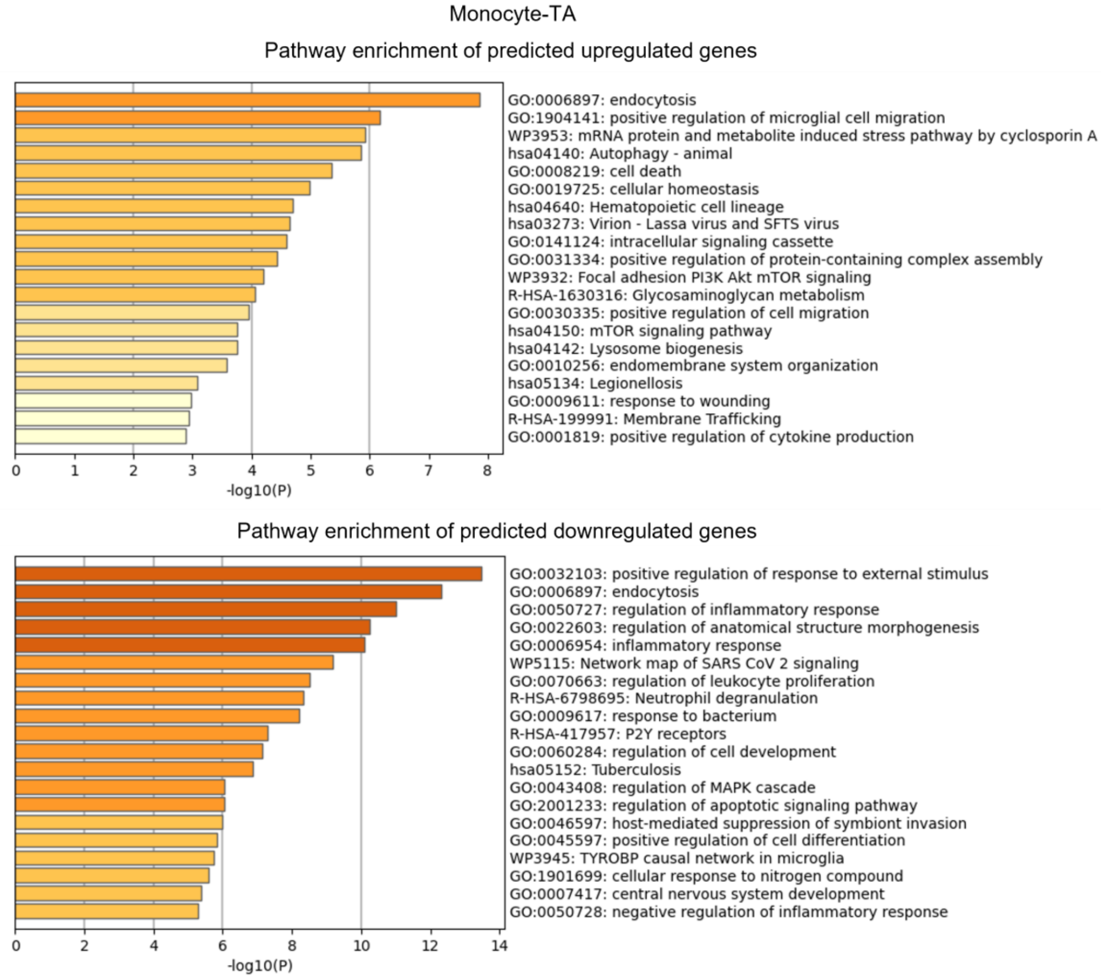


**Supplementary Fig 4. Functional enrichment of predicted triamcinolone acetonide-induced transcriptional changes in a myeloid cell context.**

The 100 most upregulated and 100 most downregulated genes were selected based on the difference in mean expression between the predicted treatment and control groups for Metascape analysis. Representative terms from each enrichment cluster are shown, using the whole human genome as the background. The horizontal axis represents $-\log_{10}(P)$, with longer bars and darker colours indicating smaller nominal P values.

**(a)** Pathway and biological process enrichment of predicted upregulated genes, mainly involving endocytosis, autophagy and cellular homeostasis.

**(b)** Corresponding enrichment results for predicted downregulated genes, mainly involving inflammatory responses, immune regulation and neutrophil degranulation. Inflammation-related terms were enriched in both gene sets, suggesting that the predicted response involves multiple aspects of immune transcriptional regulation.

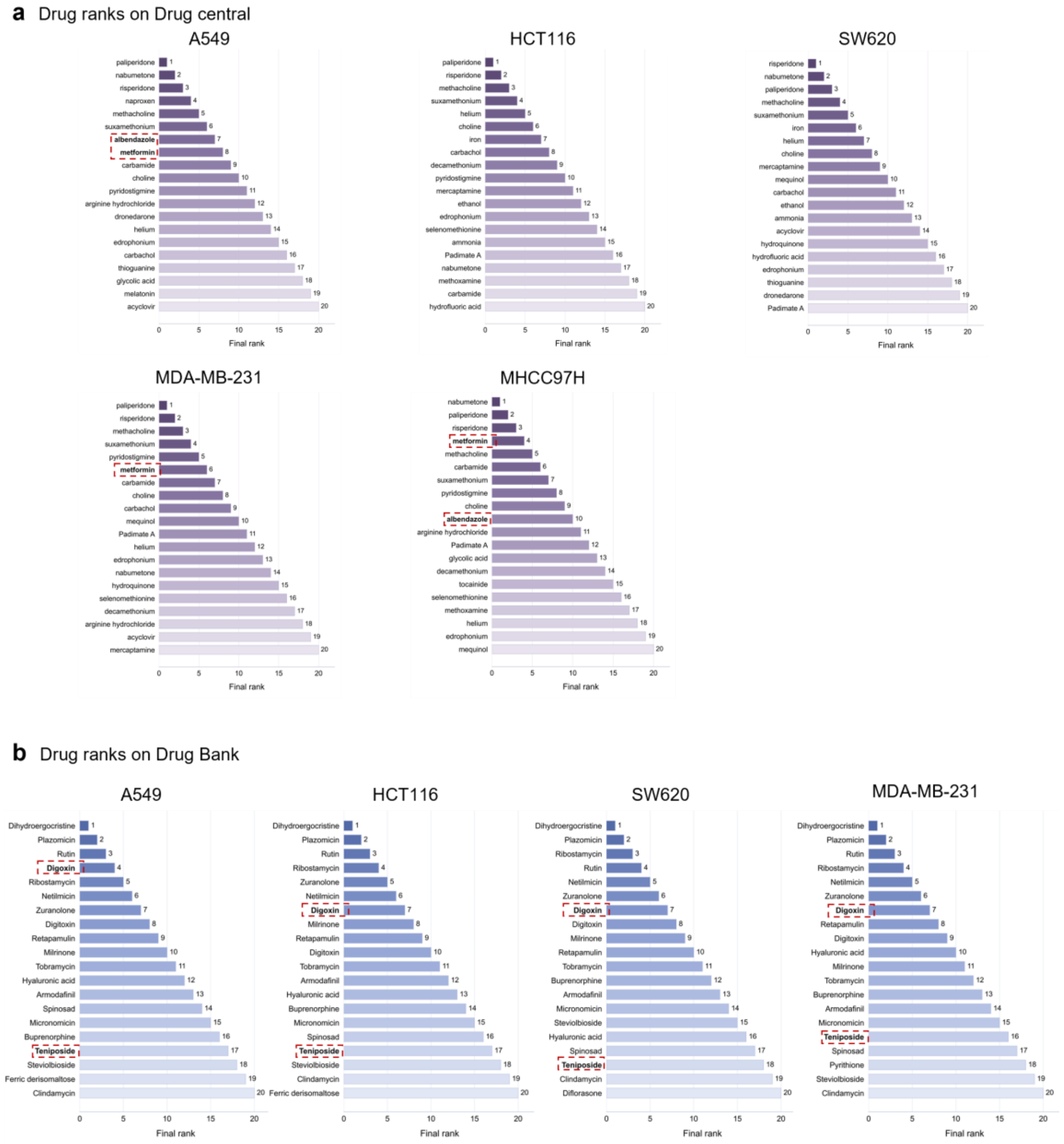


**Supplementary Fig 5. Ranking of candidate compounds across cancer cell lines.**

**(a)** Top 20 candidate compounds identified through DrugCentral screening for each of five cancer cell lines: A549, HCT116, SW620, MDA-MB-231 and MHCC97H.

**(b)** Top 20 candidate compounds identified through DrugBank screening following transfer learning on CCLE/PRISM data for each of four cancer cell lines: A549, HCT116, SW620 and MDA-MB-231. The horizontal axis and numbers at the ends of the bars indicate the final ranks, with lower values representing higher screening priority. Red dashed boxes highlight albendazole, metformin, digoxin and teniposide, showing their rankings across different cellular contexts.

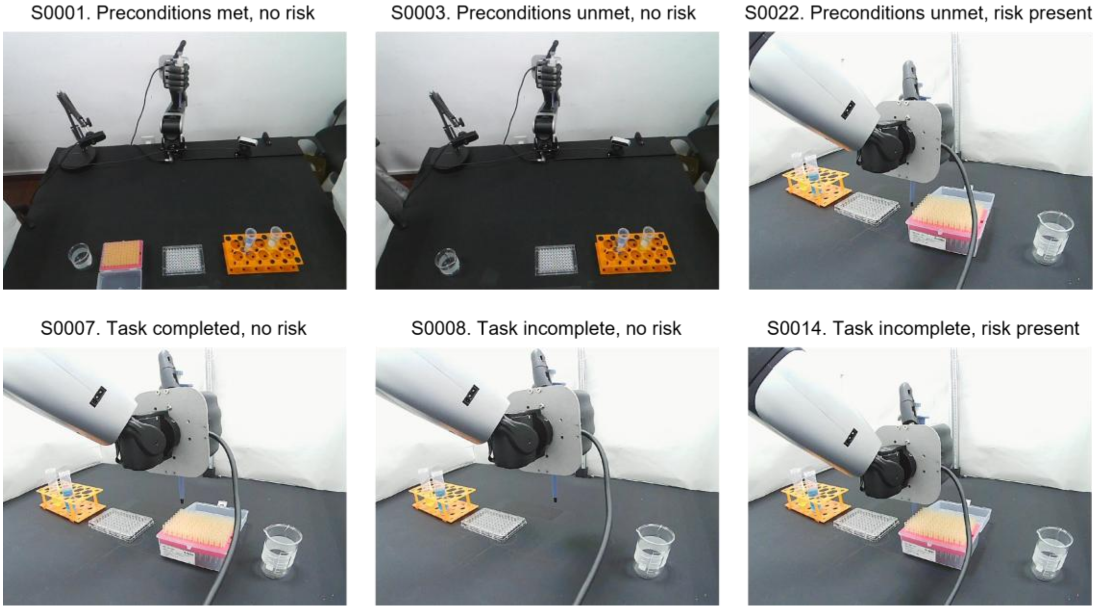


**Supplementary Fig 6. Representative test set samples for embodied action completion assessment.**

Visual states before and after the execution of two actions: moving to the tip rack and picking up a pipette tip. S0001, S0003 and S0022 represent pre-execution condition checks: S0001 indicates satisfied preconditions without risk, S0003 indicates unmet preconditions without risk, and S0022 indicates unmet preconditions with risk. The bottom row shows post-execution state checks: S0007 indicates satisfied postconditions without risk, S0008 indicates unmet postconditions without risk, and S0014 indicates unmet postconditions with risk.

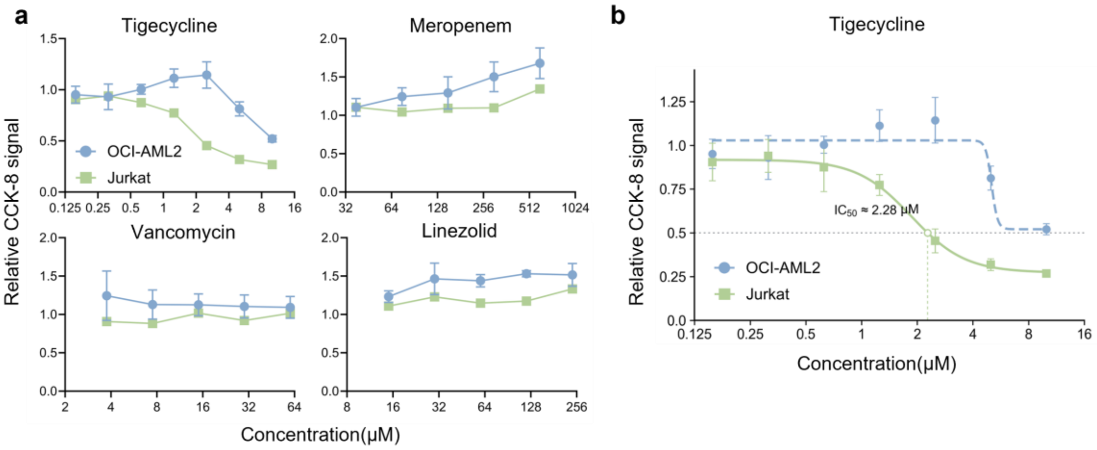


**Supplementary Fig 7. Changes in CCK-8 signals in leukemia cells and tigecycline dose–response fitting in the second experimental round.**

**(a)** Relative CCK-8 signals in Jurkat E6-1 and OCI-AML-2 cells treated with tigecycline, meropenem, vancomycin or linezolid at different concentrations in the second experimental round.

**(b)** Dose–response curves for tigecycline-treated Jurkat E6-1 and OCI-AML-2 cells, showing concentration-dependent reductions in CCK-8 signals. Curves were fitted using a four-parameter logistic model. Data are mean ± s.d. ($n = 6$). The horizontal dotted line indicates 50% of the untreated control signal, and the green guide marks the intersection of the fitted Jurkat E6-1 curve with this level, corresponding to an estimated $IC_{50}$ of approximately 2.28 μM. For OCI-AML-2 cells, the mean CCK-8 signal remained at 52.05% of the control at the highest tested concentration of 10 μM.
